# Developmental temperature shapes reproductive output in the absence of a number-quality trade-off in the winter moth

**DOI:** 10.64898/2026.11.27.769735

**Authors:** Hannah R. Glendell, Ben C. Sheldon, Rona Learmonth

## Abstract

Life-history trade-offs such as the offspring number versus quality trade-off link individual fitness to population dynamics. These trade-offs are frequently environmentally-dependent, and environmental change can therefore lead to shifts in the position of populations with respect to trade-offs. Environmental dependence of the offspring number-quality trade-off may be particularly important in holometabolous insects, which can experience different environments during different life stages. Here, we investigated how temperature at multiple developmental stages impacts the number-quality trade-off in the winter moth, *Operophtera brumata*. We used a fully factorial experiment to disentangle the effects of temperature experienced during resource acquisition (larval growth) and during resource allocation (adult stage) on clutch size, egg size, and their trade-off. We further examined the fitness consequences of egg size by measuring hatching success and larval growth rate. We found no direct effects of temperature on either trait, but structural equation modelling revealed an indirect effect of resource acquisition temperature on clutch size, almost entirely mediated by its effect on female mass: clutch size increased by 23% for each 1^o^C increase in resource acquisition temperature. We found no evidence of a number-quality trade-off under any environmental conditions. Combined with no evidence that egg size affects hatching or larval growth rate, our results suggest that egg size may not be an indicator of offspring quality in winter moths. Our results emphasise the importance of considering stage-specific effects of temperature when predicting reproductive output in changing environments.

## 1. Introduction

A central goal of ecology and evolution is to understand how individuals allocate resources to life history traits (Flatt and Heyland, 2011; Stearns, 1989). Life-history trade-offs translate individual fitness into population dynamics (Grainger and Levine, 2022). Life-history trade-offs arise because resources are limited, so an organism cannot maximally invest in all life history traits at once. They are typically described using the ‘Y-model’ of resource allocation, where resources allocated to one trait cannot be allocated to another. Instead, how organisms differentially allocate resources to survival, development and reproduction gives rise to the diversity of life history strategies on Earth. Therefore, life history trade-offs explain why there will never be a ‘Darwinian Demon’ – a hypothetical organism that is optimally adapted to all environments (Bliard et al., 2025; De Jong and Van Noordwijk, 1992; Johnson and Nassrullah, 2024; Stearns, 1989).

The offspring number-quality trade-off occurs because, all else being equal, females should always be selected to produce more offspring. However, each offspring must have enough resources to survive, and larger offspring generally have better survival prospects. Therefore, as more offspring are produced, each one receives fewer resources (Bliard et al., 2026; Smith and Fretwell, 1974; Van Noordwijk and De Jong, 1986). In 1954, Lack proposed that there exists an optimum clutch size that balances the trade-off between producing many low-quality offspring versus a few high-quality offspring. The optimum clutch size therefore influences the number of surviving offspring and by extension population dynamics.

Since Lack’s optimal clutch size theory, the environment has been shown to play a key role in shaping life-history trade-offs, and there are three distinct ways in which this could occur (*Figure 1*). Firstly, the environment can influence the strength of the trade-off. This has been observed in the number-quality trade-off in response to changes in temperature (Bliard et al., 2026; Siepielski et al., 2026), and in the survival-reproduction trade-off in response to changes in the cost of reproduction (Cohen et al., 2020). Secondly, the position of the trade-off can change due to environmentally-driven variation in resource acquisition - when resource acquisition is high, the trade-off shifts outwards from the origin. Conversely, when resource acquisition is low, the trade-off shifts towards the origin (Luhring et al., 2018; Van Noordwijk and De Jong, 1986). Finally, environmental change can alter the optimum position of the number-quality trade-off, as demonstrated in *Daphnia magna* in response to temperature (Luhring et al., 2018).

**Figure 1.**
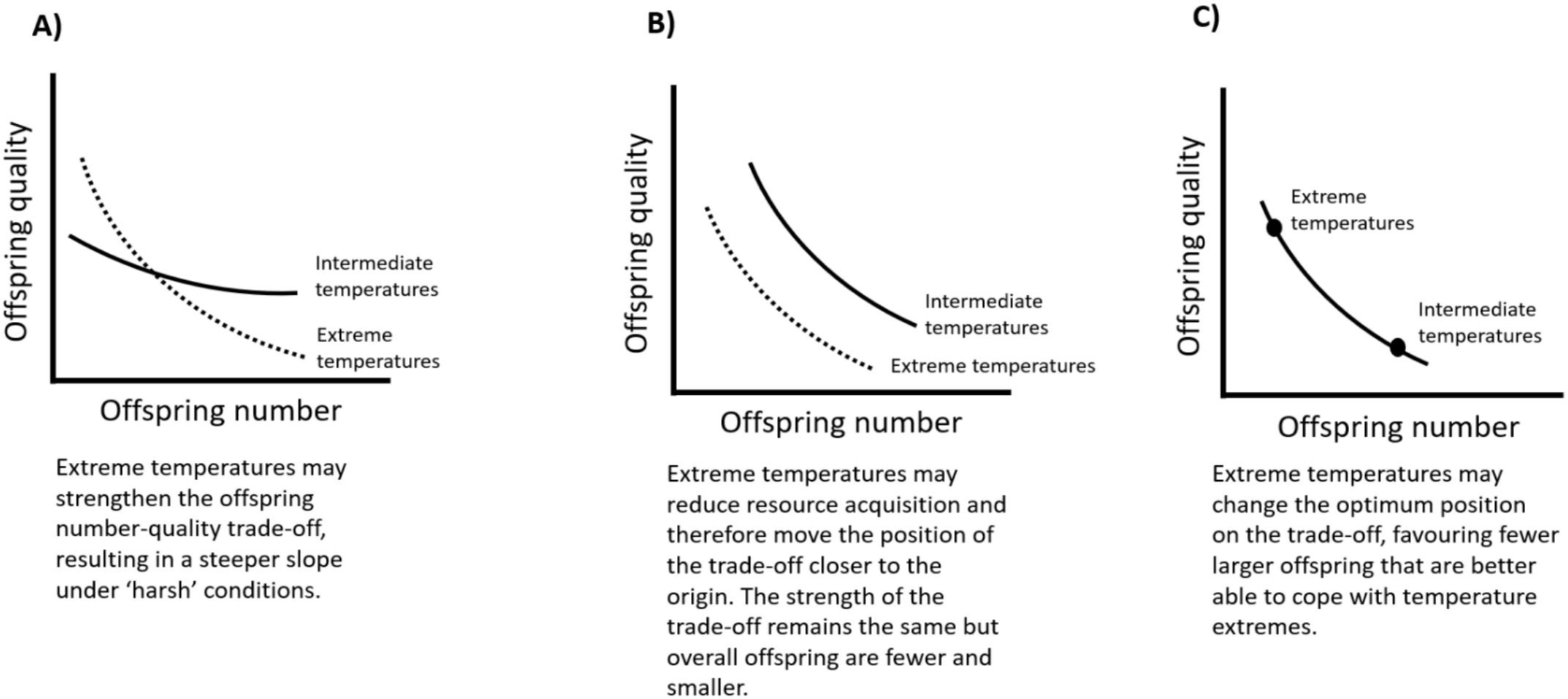
Simple graphical model illustrating possible effects of temperature on the offspring number-quality trade-off. We hypothesised that more extreme temperatures would represent ‘harsher’ environmental conditions.

Given that climate change is rapidly altering species’ environments, it is important to investigate how this might affect life history trade-offs and their component traits. Anthropogenic climate change is causing an increase in mean temperature, temperature variability, and the frequency of extreme climate events (Copernicus Climate Change Service (C3S) and World Meteorological Organization (WMO), 2025). Rising temperatures have already been documented to alter other life history traits, such as phenology (Parmesan et al., 2003) and growth rate (Burc et al., 2025; Lancaster et al., 2017), but it remains unclear how the number-quality trade-off will be affected. Recent work has found that the number-quality trade-off is often stronger under harsher ecological conditions, likely because there is a greater fitness benefit to producing larger offspring (Bliard et al., 2026). However, what constitutes ‘harsh conditions’ varies for different species - for yellow-bellied marmots this means little overwinter snow and high summer temperatures; while for great tits this means years of high population density, low precipitation, low temperature, and low food availability (Bliard et al., 2026). Experimental control of environmental conditions offers the potential to study responses across precisely-defined gradients.

Egg size is widely assumed to be a proximate measure of offspring quality (Boivin and Gauvin, 2009; Clifford and Anderson, 2001; Fischer and Fiedler, 2001; Mäenpää and Smiseth, 2017; Smith and Fretwell, 1974; Torres-Vila and Rodríguez-Molina, 2002), and has been shown to be temperature sensitive. There is a well-documented size-temperature rule in ectotherms whereby eggs tend to be larger in cooler conditions, and smaller in warmer conditions, independent of the effect of maternal size (Atkinson et al., 2001; Fischer et al., 2004; Klaus, Fischer et al., 2003). This variation in egg size can have fitness consequences for the offspring, with evidence for effects on hatching success (Klaus Fischer et al., 2003), resistance to starvation (Torres-Vila and Rodríguez-Molina, 2002), and survival (K. Fischer et al., 2003; Torres-Vila and Rodríguez-Molina, 2002). On the other hand, non-adaptive explanations that egg size variation arises due to physiological constraints have been proposed (Ernsting and Isaaks, 2000). It is not yet clear how the size-temperature rule interacts with the offspring number-quality trade-off, and how this might affect offspring fitness.

As ectotherms, insects are particularly sensitive to temperature changes, because their metabolic rate increases with warming temperatures (Burc et al., 2025; Lancaster et al., 2017; Van Dis et al., 2021). Additionally, many insects have life cycles that can respond differently to temperature changes. Holometabolous insects are those that undergo complete metamorphosis and have distinct life stages – egg, larva, pupa, and adult (Flatt and Heyland, 2011). These life stages can experience different seasonal environments and microclimates, and can have different physiological sensitivities to temperature (Kingsolver et al., 2011; Zhang et al., 2015). As a holometabolous insect, the winter moth (*Operophtera brumata* L.) is an ideal model organism for investigating the effect of temperature experienced at different life stages on the offspring number-quality trade-off. Each life stage is exposed to different seasons, making it ideal to study the effects of temperature variation across the year. When the eggs hatch in the spring, the larvae feed on the newly emerged leaves of their host trees (Peterson and Nilssen, 1998). This is the only life stage that feeds, and so can be considered the period of ‘resource acquisition’ (*Figure 2*). Final-instar larvae descend to the ground on silken threads in late May and pupate over summer to emerge as adult moths in the winter. Females are brachypterous (have reduced wings) and crawl up trees to lay their eggs near closed buds (Peterson and Nilssen, 1998). These stages can be considered the period of ‘resource allocation’ since individuals must rely on the resources acquired as a larva for survival, development, and reproduction as a pupa and adult.

**Figure 2.**
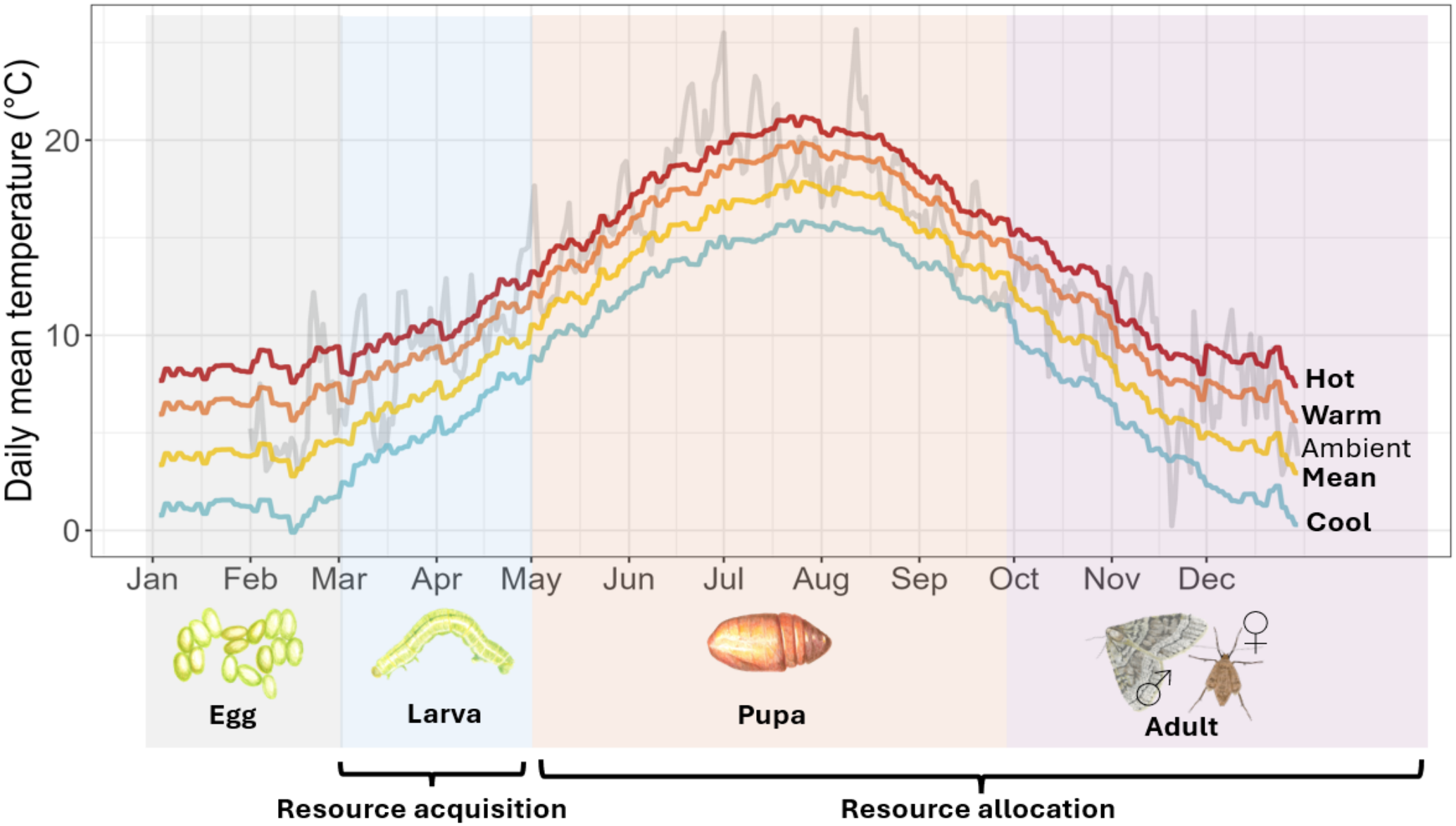
Daily mean temperature in each of the temperature treatments, over the course of the year 2025. The coloured lines show the incubator treatments, the grey line shows the temperature experienced by the ambient control group. Ambient temperature was recorded from the February 1 onwards

In this study we used experimental temperature manipulation to investigate how temperature experienced across life cycle stages affects (i) clutch size and egg size and (ii) the trade-off between them (i.e. the offspring number-quality trade-off) in the winter moth. We further examined the fitness consequences of egg size variation by quantifying the effects of egg size on hatching success and larval growth rate.

## 2. Methods

### Origin of experimental animals

Winter moths were collected in Wytham Woods, Oxford, in November and December 2024, initially for use in another experiment (Learmonth et al., 2026b). Seventy-five adult moths were caught using ‘lobster pot’ traps which intercepted females as they crawled up the tree trunk. Traps were set up on both the north and south faces of 20 oak trees (*Quercus sp*.) along a 2 km transect across the woods. We emptied traps three times a week to collect the winter moths. Females were housed individually in 15 ml tubes with a roll of tissue for oviposition. The eggs were stored outside at ambient conditions until January 2025, when each clutch was split across the four temperature treatments.

#### 2.1 Does developmental temperature affect the offspring number-quality trade-off?

To test the effect of developmental temperature on the offspring number-quality trade-off in the winter moth, we assigned larvae to one of four temperature treatments for rearing (*Figure 2*). Upon pupation, we once again split each larval treatment into the four temperature treatments to create a fully factorial experimental design (*Figure 3*). This allowed us to untangle the effects of temperature experienced during resource acquisition (larval stage) and resource allocation (pupal and adult stage), by counting and measuring the resulting eggs. We then conducted a second experiment in which we investigated the fitness effects of egg size by measuring the hatching success and growth rate of the resulting larvae.

**Figure 3.**
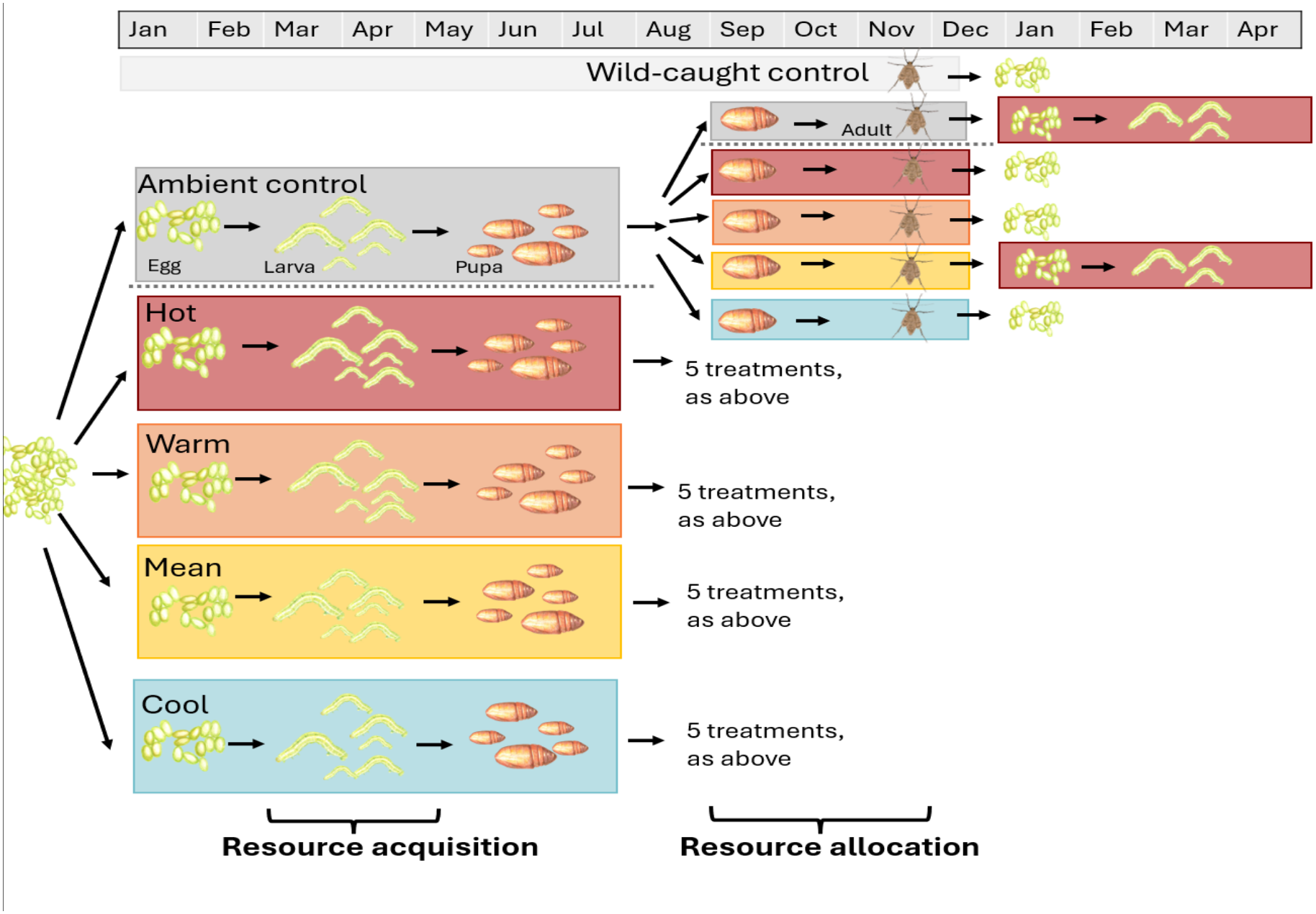
Experiment setup. Using a 5×5 fully-factorial experimental design, we assigned winter moths to one temperature treatment during resource acquisition, and another temperature treatment during resource allocation. We caught an additional control group of wild winter moths in November 2025. To investigate fitness effects of egg size, we reared eggs from ‘ambient-ambient’ and ‘ambient-mean’ treatment combinations, in the hot incubator.

### Temperature treatments

The four treatments (cool, mean, warm, and hot) were programmed into PHCbi MLR-352-PE incubators housed at the John Krebs Field Station, Oxfordshire, (51.78°N, 1.31°W). The ‘mean’ treatment was calculated using 50 years (1965 – 2016) of temperature records from HadUK-Grid Gridded Climate Observation (Hollis et al., 2022). The daily maximum, minimum, and mean temperature from the 5km grid covering Wytham Woods were interpolated using the R package *chillr* (Luedeling et al., 2025), to generate hourly temperatures. Due to limitations in incubator programming memory, hourly temperatures were averaged in 2-hour increments. To calculate the other treatments, the standard deviations of monthly mean temperatures were added or subtracted to each 2-hourly temperature, such that there was more temperature variation in spring than in winter, consistent with historical data. This generated the ‘cool’ (−1.5 SD), ‘warm’ (+1.5 SD) and ‘hot’ (+2.5 SD) treatments (*Figure 3*). All incubators had the same light conditions, following a monthly average light-dark regime. See (Learmonth et al., 2026b) for full details. To serve as a control, an ‘ambient’ group were raised outside where they experienced natural seasonal temperature fluctuations. The temperature they experienced was recorded using a TOMST® Thermologger device placed inside the plastic container housing the moths.

To test whether laboratory conditions affected how adults allocated resources, we caught a second control group of wild females in November 2025. We caught these females in Wytham Woods using the same protocol used to collect the 2024 sample, except that we set traps at only six trees identified as having high winter moth abundance in 2023. Each ‘wild’ female was then housed in the same conditions as the ‘ambient’ group.

We compared the conditions experienced by the ambient control group to the incubator treatments by calculating the mean temperature in ambient conditions and in the incubator treatments. To quantify differences in temperature variability, we also calculated the mean change in daily mean temperature, and the standard deviation of change in daily mean temperature. To do this, we defined the periods of ‘resource acquisition’ and ‘resource allocation’. During both resource acquisition and resource allocation periods, the mean ambient (outdoor) temperature was in between the mean temperature in the ‘warm’ and the ‘hot’ incubators (*Appendix 4, Table A2*). However, during both periods, the standard deviation of change in daily mean temperature was over four times greater in ambient conditions than in the incubator treatments (*Appendix 4, Table A2*), showing that ambient temperature was much more variable than the incubator treatments (*Figure 2*).

### Rearing larvae

The 2024 sample began hatching on March 13, 2025, at which point up to 15 larvae were housed together in a plastic pot and provided with food *ad libitum*. Larvae were initially fed with cherry (*Prunus sp*), but switched to oak (*Quercus sp*) once it became available after April 25. When the larvae pupated in early summer, they were once again split across the four temperature treatments and the ambient treatment, to create a 5×5 fully factorial experimental design (*Figure 3*). This allowed us to separate the effects of resource acquisition and resource allocation temperature on clutch size and egg size. In total, 1912 pupae were housed individually in pots with a cotton pad and approximately 30 ml of sterile vermiculite substrate. They were sprayed with distilled water every 16 days to prevent desiccation.

We checked pupae for emergence every two days from the first adult emergence (3^rd^ November 2025). When adult moths emerged, we weighed the females and transferred them to a clean pot with two circles of tissue paper on which to oviposit. Females were mated with males from the same larval x pupal treatment combination by transferring the male into the female’s pot. Mated pairs were housed together until the female’s death, and siblings were not mated together. Any pupae that remained un-emerged after the March 4, 2026 we considered dead.

### Egg counting and measuring

Fertile winter moth eggs change colour from green to orange several weeks after laying. We manually counted all eggs in each clutch after female death, and recorded the number of orange and green eggs, as well as total clutch size. From each clutch, we photographed ten eggs next to a 1mm scale bar using a DinoLite microscope. Where possible, we only included orange (fertile) eggs in the photographs, but we included green eggs if there were fewer than ten orange eggs in a clutch. 29 clutches consisted of fewer than ten eggs, in which case we photographed and measured all available eggs from that clutch.

We calculated the cross-sectional area of each egg using ImageJ (Schneider et al., 2012). First, we transformed each photograph into a black-and-white image and then calculated the area of each white egg shape (*Appendix 1*). We analysed images blind to treatment information, and calculated the mean egg size per clutch. We tested the repeatability of mean egg size by taking repeat photographs of 24 clutches and calculating the intra-class correlation coefficient (ICC). Mean egg size was highly repeatable within each clutch: ICC = 0.96 [95% CI = 0.91,0.97] for two different photographs of the same set of eggs, and ICC = 0.90 [95% CI = 0.78, 0.96] for different sets of eggs from the same clutch.

#### 2.2 Does egg size affect larval fitness?

To investigate whether egg size affects larval fitness, we reared eggs from two treatment groups with contrasting mean egg size, to maximise egg size variation. We then measured the hatching success and growth rate of the resulting larvae. Since acquisition temperature did not affect egg size, but eggs laid in ambient allocation conditions were significantly larger, we selected eggs that were in ambient during acquisition but in either ambient or mean during allocation (*Figure 3*).

We selected ten clutches from these treatment combinations and individually photographed ten eggs from each clutch, resulting in 200 eggs selected for rearing to larvae. We measured these 200 eggs from the photographs so that we could correlate individual egg size with hatching success and larval growth rate. Again, we assigned each photograph a random code and measured blind to treatment information. Furthermore, for 24 eggs we took two photographs to measure the repeatability of individual egg measurements. Measurements were highly repeatable with ICC = 0.87 [95% CI = 0.74, 0.95].

Next, we placed each egg alone in a plastic pot and transferred all eggs to the ‘hot’ incubator treatment on February 17, 2026. Prior to this date all eggs were stored in their resource allocation temperature treatments. In order to overcome logistical constraints on timing, and to avoid introducing timing differences between treatments, we reared all the eggs and subsequent larvae in the hot treatment.

### Rearing larvae

After the first hatch we checked all eggs every second day. Winter moth eggs turn black around five days before hatching (Buse and Good, 1996), at which point we added a leaf to the plastic pot for the larva to feed on upon hatching. Larvae were initially fed with cherry (*Prunus sp*.) leaves and then with oak (*Quercus sp*.) from the April 17 onwards. We provided fresh leaves every second day, and each larva was weighed every six days until pupation, starting at 18 days after hatching. Larvae could not be weighed before 18 days old because they weighed less than 0.01mg, which was the repeatability threshold of the analytical balance.

#### 2.3 Statistical analysis

We investigated the *<u>direct</u>* effects of temperature on clutch size and egg size using generalised linear mixed models. We modelled how clutch size was predicted by the interaction between larval and pupal temperature, while including female mass as a fixed effect and grandmother identity as a random effect. We modelled total clutch size, including unfertilized (green) eggs, since these still represented an investment of resources. We fitted a negative binomial model for clutch size, because the count data were over-dispersed. To model egg size, we used the same predictor variables as for clutch size, but we fitted individual egg measurements rather than clutch-level means. We included maternal identity nested within grandmaternal identity as a random effect.

We used structural equation modelling (SEM) to investigate possible *<u>indirect</u>* relationships between temperature, female mass, clutch size and egg size. Structural equation modelling is used to model multiple predictor and response variables in a single causal network. Hypothesized causal relationships are represented using path diagrams, and then SEM is applied to test this causal structure. We applied piecewise structural equation modelling (also called path analysis) with the package *piecewiseSEM* (Lefcheck, 2016) because it allowed us to model clutch size using a negative binomial distribution.

SEM requires continuous predictor variables, so we converted the categorical treatments into continuous temperatures by using life cycle dates of wild winter moths from Wytham Woods in 2025 (Morley et al., 2025). We used these dates to define the period of resource acquisition and allocation, and calculated the mean temperature in each incubator treatment during each period (*Appendix 4*). Because we converted temperature to a continuous variable, we did not include either control group in the path analysis, because our earlier analysis revealed that they experienced much greater temperature variability than the incubator treatments (*Appendix 4*). We removed clutches of zero eggs because *piecewiseSEM* cannot fit hurdle models, which are used to model separate processes leading to zero and non-zero counts. Hurdle models fitted separately found that no fixed effect explained why some females laid no eggs, therefore removing these clutches should not have affected the PSEM (*Appendix 5*.*4*). We used the package *semEff* (Murphy, 2024) to calculate standardized and unstandardized coefficients and their bootstrapped 95% confidence intervals.

We tested for a trade-off between clutch size and egg size by fitting separate linear models for laboratory-reared and wild-caught moths. For laboratory-reared moths we modelled how egg size was affected by clutch size, acquisition temperature, allocation temperature and female mass. To test whether the trade-off was temperature-dependent, we included interactions between clutch size and acquisition temperature, and clutch size and allocation temperature. We included grandmother identity as a random effect to account for possible genetic effects on the trade-off. For wild-caught moths we fitted clutch size as the only predictor of egg size, because data on female mass, temperature experience, and genetic relationships were unavailable.

Next, we investigated whether egg size affected hatching success or growth rate of the resulting larva. We modelled hatching success using a binomial model with egg size and maternal allocation temperature as fixed effects, and clutch identity as a random effect. To calculate relative growth rate, we fitted models of log (larval weight) over time for each larva. Growth was non-linear (growth rate slowed down as larvae approached pupation) so we included a quadratic term in the models. The linear coefficient of each model therefore gave the maximum relative growth rate of each larva (Paine et al., 2012). We then modelled whether relative growth rate was predicted by egg size and maternal allocation temperature, while including clutch identity as a random effect. We did not calculate growth rate for the 47 larvae that died before pupation.

We conducted all statistical analyses in R 4.5.2 (R Core Team, 2025), and checked model fit by examining Q-Q plots and residual versus fitted values (*Appendix 6*). We tested the fixed effects of acquisition temperature, allocation temperature, and their interaction using a type III ANOVA.

## 3. Results

817 adult moths emerged and were mated from the 5×5 factorial experiment, of which 53.5% were female. 349 (79.9%) females were mated, of which 313 (89.7%) laid at least one egg. Larval survival to pupation varied by temperature treatment, resulting in different numbers of pupae from each *<u>acquisition</u>* treatment going into each *<u>allocation</u>* treatment. This subsequently resulted in very few adult females emerging that experienced cool (9) and mean (24) resource acquisition treatments, compared to warm (105), hot (114), and ambient (97) acquisition treatments (*Appendix 2, Table A1*). Therefore, because of small sample size, cool and mean acquisition treatments were excluded from subsequent models of clutch size and egg size. 76 ‘wild’ females were caught in Wytham Woods in November 2025, of which 69 laid at least one egg. In total 44,185 eggs were counted across all females in this study, and clutch size ranged from 1 to 386 eggs (median = 91, IQR = 145). We measured 3381 eggs from 382 photographs, and individual egg area ranged from 0.13mm^2^ to 0.29mm^2^ (mean = 0.206, SD = 0.018); see *Appendix 3* for distributions of clutch size and egg size. In total, 181 out of 200 (90.5%) of eggs hatched. 134 larvae were measured up until pupation. Later-emerging larvae were often observed developing faster, and therefore of the 134 larvae, 133 were weighed up to day 36, 88 were weighed up to day 42, and five were weighed at day 48. Therefore, when modelling growth rate, larvae had varying numbers of recorded weights depending on whether they emerged early or late.

### Direct effects of temperature on clutch size and egg size

Linear models suggested no direct effect of temperature during either the acquisition or allocation stages on clutch size (acquisition temperature: *χ*^2^= 1.18, df = 2, p = 0.55; allocation temperature: *χ*^2^= 2.42, df = 4, p = 0.66). Their interaction was also not significant (*χ*^2^= 3.65, df = 8, p = 0.89). Instead, female mass was the only significant predictor of clutch size (log-scale est = 0.04, SE =0.009, z = 4.52, p = <0.0001). Grandmother identity explained just 4% of the variation in clutch size. Wild caught female moths laid a significantly smaller clutch size than did females in ambient acquisition conditions (log-scale est = −0.36, SE = 0.15, z = −2.41, p = 0.016). However, this was most likely because wild moths were often observed laying eggs in the traps before they were collected.

Resource allocation temperature had a significant effect on egg size (*χ*^2^= 20.73, df = 4, p = <0.001). This was driven by significantly larger eggs in the ambient allocation treatment than in cool (est = −0.0105, SE = 0.0044, t = −2.38, p = 0.018), mean (est = −0.0155, SE = 0.0041, t = −3.80, p = <0.001), warm (est = −0.0140, SE = 0.0044, t = −3.17, p = 0.0017) and hot (est = −0.0178, SE = 0.0043, t = −4.15, p = <0.0001) allocation treatments (*Figure 4*). Acquisition temperature had no significant effect on egg size (*χ*^2^= 4.43, df = 2, p = 0.11) and neither did female mass (*χ*^2^= 0.0015, df = 1, p = 0.97). The interaction between acquisition and allocation temperature was not significant (*χ*^2^= 10.76, df = 8, p = 0.22). Mother identity nested within grandmother identity explained 27% of variation in egg size, while grandmother identity alone explained 14%, suggesting a genetic component to egg size variation. Wild moths laid significantly smaller eggs than ambient allocation treatment (est = −0.01, SE = 0.0017, t = −5.94, p = <0.0001).

**Figure 4.**
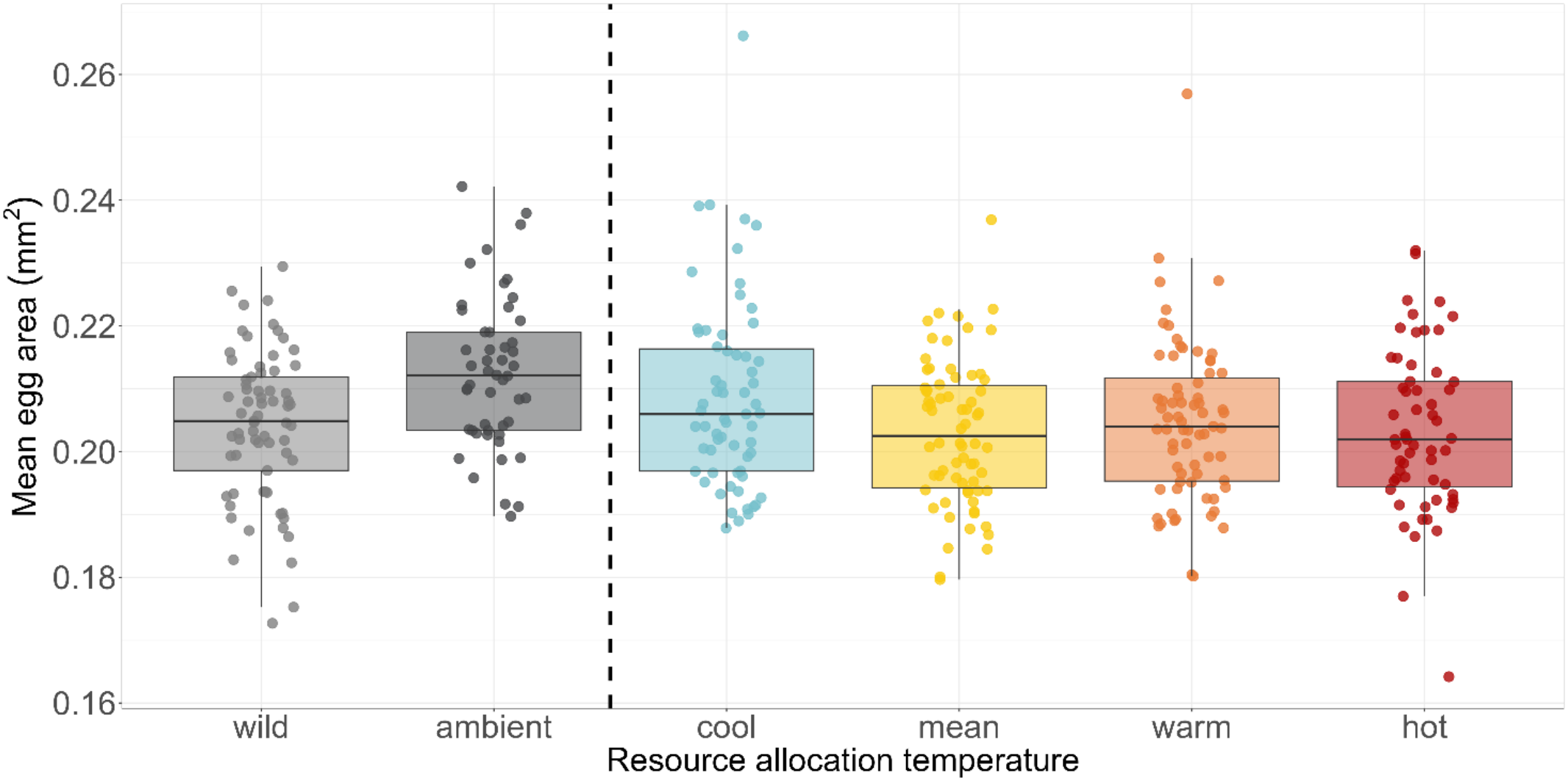
Observed egg size across resource allocation temperature. Each datapoint represents the mean egg size in one clutch, with a total of 384 clutches plotted. Boxplots show median and quartiles of raw data points (plotted).

### Indirect effects of temperature on clutch size and egg size

Due to small sample size in cool and mean acquisition treatments (*Appendix 2, Table A1*), only warm and hot acquisition treatments were included in the path analysis. This resulted in 167 clutches included in this model. Standardised coefficients revealed that increased resource acquisition temperature resulted in increased female mass (est = 0.54, 95% CI = [0.42, 0.64]); and that larger females laid larger clutches (est = 0.23, 95% CI = [0.09,0.35]). Confirming the results presented above, there was no significant direct effect of acquisition temperature on clutch size (est = −0.003, 95% CI = [-0.12, 0.12]). Instead, there was a significant indirect effect of acquisition temperature on clutch size, mediated by the effect of female mass (est = 0.12, 95% CI = [0.043, 0.20]. All other path coefficients were non-significant; neither acquisition nor allocation temperature had any significant effect on egg size (*Figure 5*). These standardized coefficients corresponded to a 5.97mg increase in female mass for every 1°C increase in mean acquisition temperature (95% CI = [4.35, 7.79]). Every 1mg increase in female mass was associated with a 3.67% increase in clutch size (95% CI = [1.61,5.76]). The total effect (the combination of direct and indirect effects) showed that every 1°C increase in acquisition temperature corresponded to a 23% increase in clutch size (95% CI = [4.60, 44.41]) (*Figure 6*).

**Figure 5.**
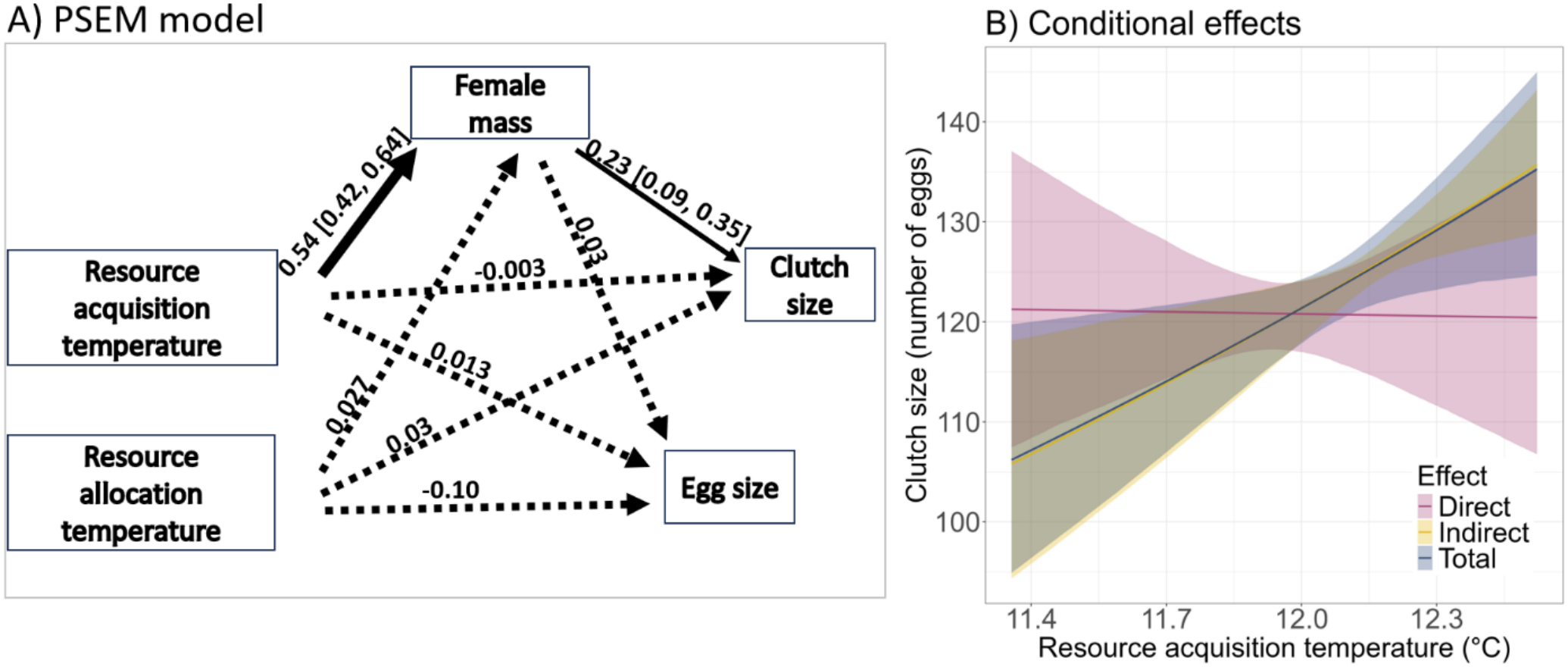
A) Standardised path coefficients form the PSEM mode, where the direction of the arrow shows the direction of the causal relationship. Solid arrows show significant relationships and are scaled by effect size; dashed arrows show non-significant relationships. Significant paths have bias-corrected and accelerated (Bca) 95% confidence intervals shown in square brackets. Path coefficients and confidence intervals generated by bootstrapping 10,000 times. B) Conditional effects of direct, indirect and total effects of resource acquisition temperature on clutch size.

**Figure 6.**
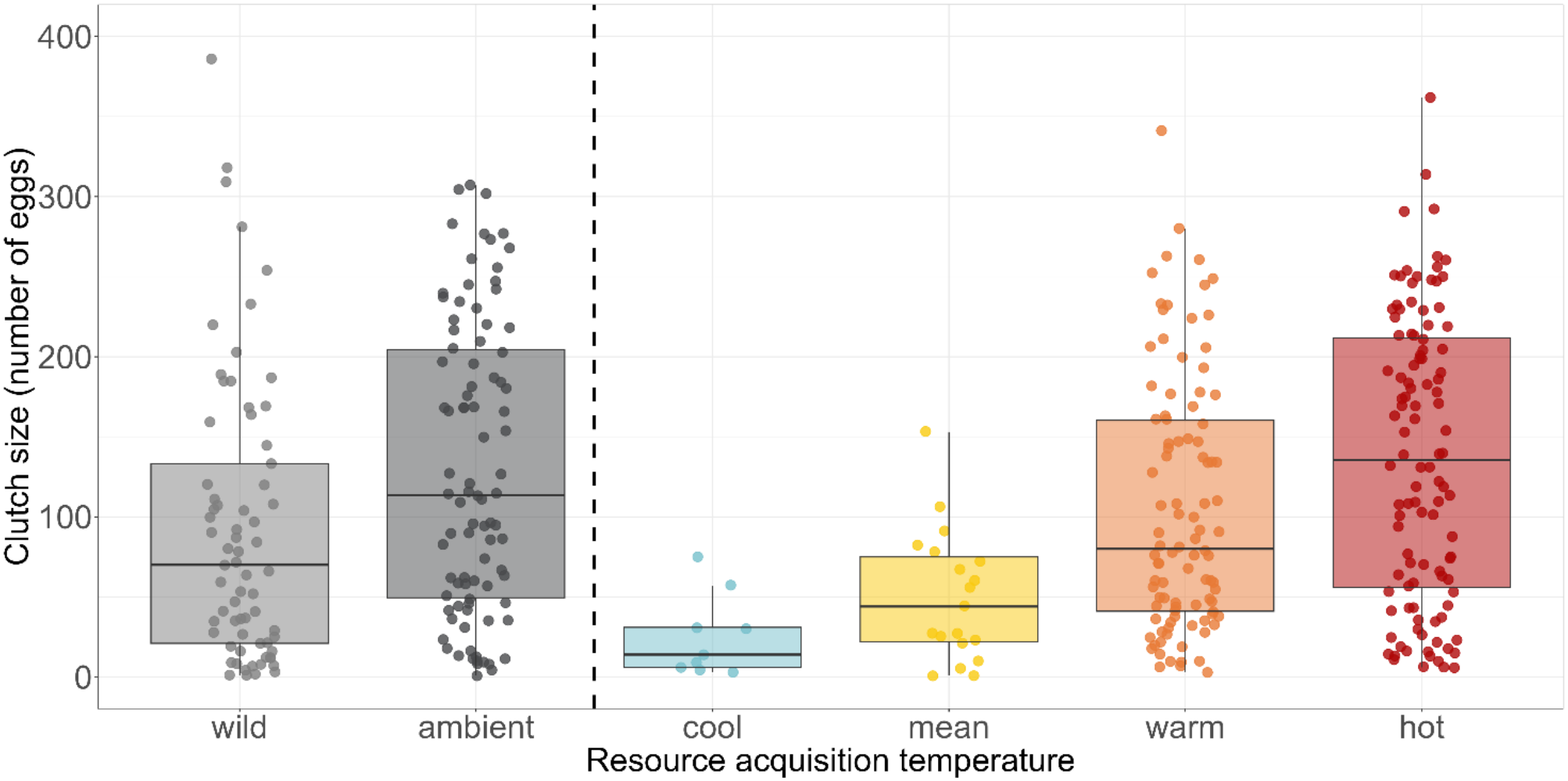
Observed clutch size across resource acquisition temperature. Each datapoint represents one clutch and boxplots show median and quartiles of raw data points (plotted). Clutches of zero eggs are not plotted since these were not included in the PSEM model.

### The offspring number-quality trade-off

There was no evidence of a trade-off between offspring number and quality in either wild-caught or laboratory-reared moths (*Figure 7)*. In laboratory-reared moths, clutch size was not a significant predictor of egg size (est = 1.75 × 10^−5^, SE = 2.77 x10^−5^, t = 0.63, p = 0.53). The interaction between clutch size and acquisition temperature was not significant (*χ*^2^= 0.40, df = 2, p = 0.82), and neither was the interaction between clutch size and allocation temperature (*χ*^2^= 2.71, df = 4, p = 0.61). In wild moths, clutch size was also not a significant predictor of egg size (est = −1.59 × 10^−6^, SE = 1.65 × 10^−5^, t = −0.096 p = 0.92).

**Figure 7.**
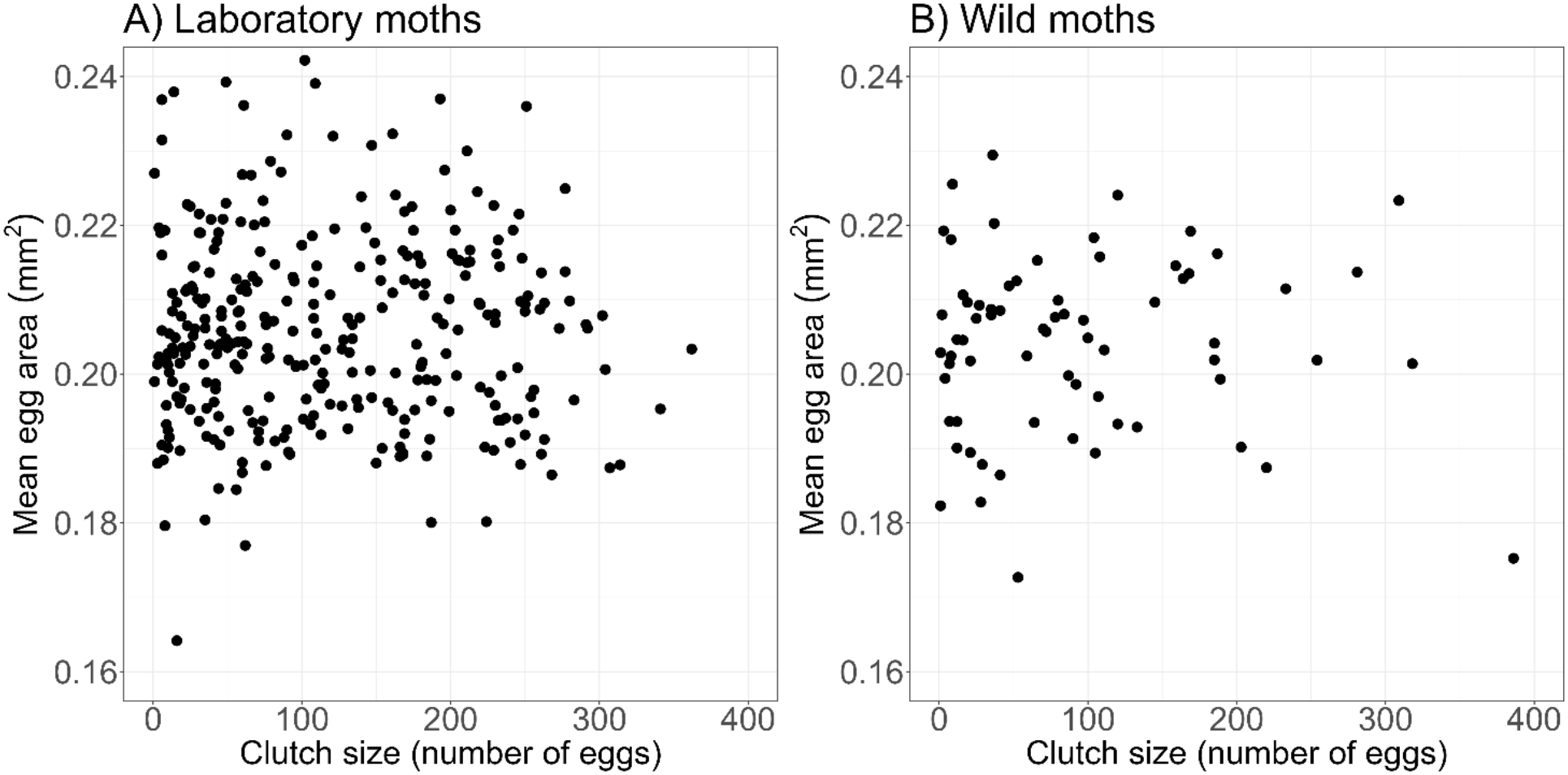
The relationship between clutch size and egg size in A) 313 laboratory-reared moths, and B) 69 wild-caught moths. Each data point represents one clutch.

### Fitness effects of egg size

Hatching success was not affected by egg size (logit-scale est = −18.47, SE = 15.99, z = −1.15, p = 0.25) or allocation temperature (logit-scale est = −1.20, SE = 0.75, z = −1.59, p = 0.11). Clutch identity explained 19% of variation in hatching success. Larval growth was non-linear (*Figure 8A*) and growth rate ranged from 0.17 to 1.46 mg.mg^−1^.day^−1^ (mean = 0.74, SD = 0.17). Larval growth rate was not affected by egg size (est = 0.25, SE = 1.0, t = 0.25, p = 0.80) (*Figure 8B*), or by maternal allocation temperature (est = 0.063, SE = 0.048, t = 1.30, p = 0.21). Clutch identity explained 27.8% of variation in growth rate.

**Figure 8.**
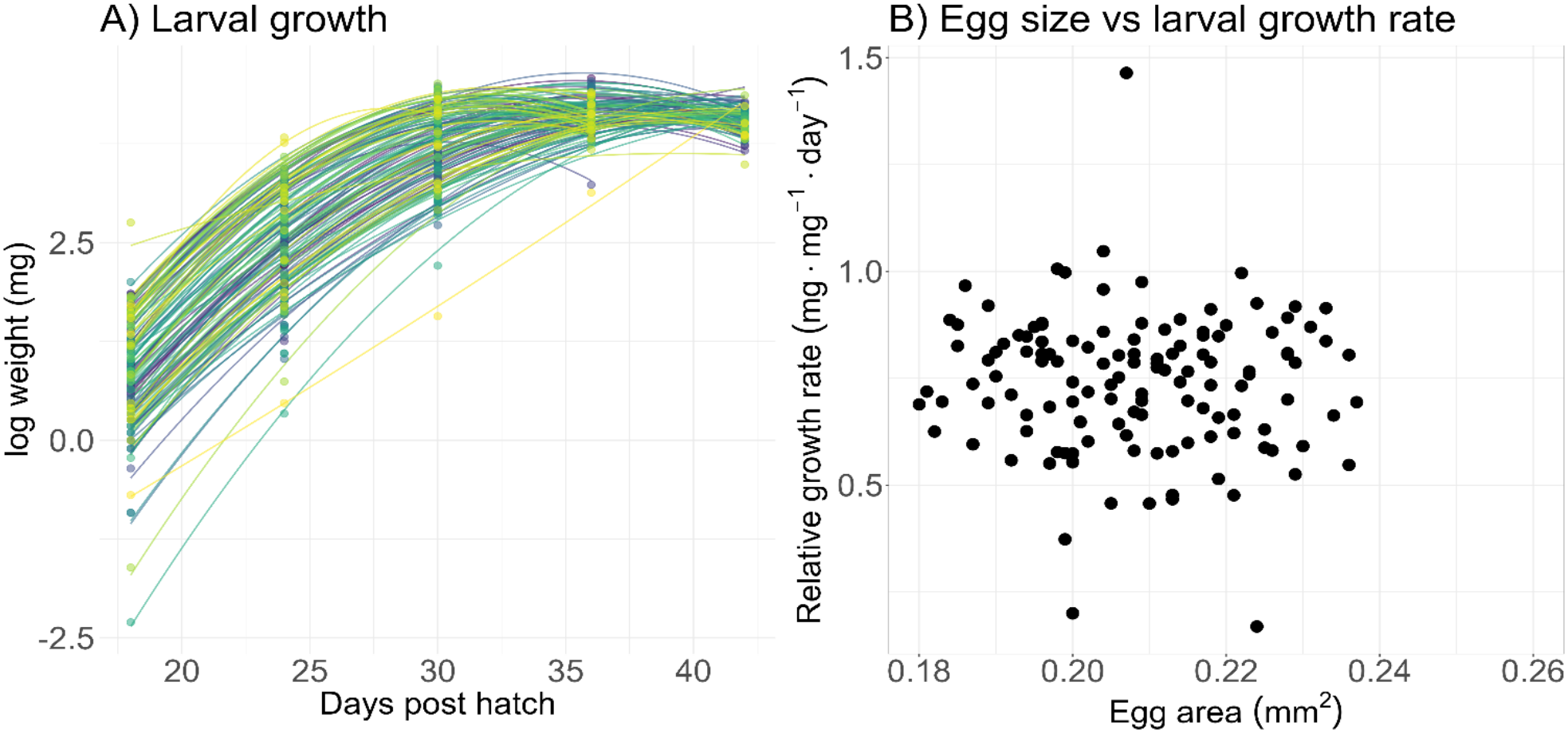
A) Modelled growth rates of 134 larvae that survived until pupation B) Larval growth rate was not affected by egg size.

## 4. Discussion

Employing a fully factorial design, we reared winter moths in different temperatures during resource acquisition and allocation stages. Temperature had no direct effect on clutch size or egg size, but we found a strong indirect effect, such that increased resource acquisition temperature increased clutch size, through effects on female mass. This suggests that warmer spring temperatures could lead to increased winter moth populations due to larger clutches. It also suggests that the effect of climate change of reproductive allocation in holometabolous insects depends on the life stage affected. We found no evidence of a number-quality trade-off under any environmental conditions, and no evidence that egg size affected hatching success or growth rate.

Contrary to expectation under the size-temperature rule, mean temperature did not affect egg size. Although demonstrated in some insects (Ernsting and Isaaks, 2000; Fischer et al., 2004), the size-temperature rule is not universal: a meta-analysis of 58 studies on species including insects found no significant effect of temperature on body size (Grainger and Levine, 2022). Instead, we found that winter moth eggs were larger when laid in ambient conditions. Possibly, this may be linked to the greater temperature variation in the ambient conditions. Wild winter moths laid significantly smaller eggs than moths reared under ambient conditions, but it is unclear what may have caused this effect.

Resource acquisition temperature indirectly affected clutch size through the effect of female mass. We found that a 1°C increase in mean temperature during resource acquisition resulted in ~6mg increase in female mass. Indeed, larvae were larger in warmer conditions, which is likely to have led to larger adults. Insect metabolism is known to increase at warmer temperatures (Burc et al., 2025; Flatt and Heyland, 2011; Harvey et al., 2023), and winter moth development is temperature sensitive (Rattigan et al., 2026; Van Dis et al., 2021). We suggest that warmer temperatures increase larval metabolism, which increases resource acquisition and therefore female mass. A similar effect has been reported in seed beetles (*Callosobruchus maculatus)* (Burc et al., 2025), and in winter moths could result in increased herbivory on host trees. In our experiment, larger winter moths invested in producing more eggs, not larger eggs. This has been reported in some other Lepidoptera species (Bauerfeind and Fischer, 2008; Green et al., 2021).

Together, these two direct effects led to a 23% increase in clutch size for each 1°C increase in mean resource acquisition temperature. This effect might suggest that, warmer springs would lead to increased winter moth larval populations the following year, through effects of clutch size, but may also be modulated by density-dependent mortality. For insectivorous birds such as blue tits (*Cyanistes caeruleus*), winter moth larvae represent a major food source for their offspring, and indeed blue tit population sizes correlate with winter moth abundance in the preceding year at national scales (Evans et al., 2024). Such a carry-over effect of spring temperature on winter moth larval populations the following year could lead to higher fledgling success of blue tits or other insectivorous birds that prey on winter moths. Other studies also report an increase in insect fecundity with warming temperatures (Klaus Fischer et al., 2003; García-Barros, 2000), but here we demonstrate that in winter moths this is driven by temperature experienced during the larval stage.

Our finding that temperature only indirectly affected clutch size supports the growing consensus that we may need a more nuanced approach to studying life-histories than simple correlations between two traits (Garland et al., 2022; Johnson and Nassrullah, 2024; Siepielski et al., 2026). Many competing traits must be balanced, often with hierarchical resource allocation (Johnson and Nassrullah, 2024). As demonstrated here, structural equation modelling is a useful tool to investigate the direct and indirect interactions between multiple traits, their underlying mechanisms, and their context-dependence, and may provide a more integrated way of studying life-history trade-offs than the bivariate Y-model.

We found no evidence for a trade-off between egg size and number, possibly due to variation in resource acquisition. Life history trade-offs are best demonstrated when variation in resource acquisition is relatively small and average resource acquisition is high (Van Noordwijk and De Jong, 1986). While all clutches were provided with an excess of leaves, resource acquisition was not directly controlled because the larvae were originally reared for use in another experiment where this was not essential (Learmonth et al., 2026a). Furthermore, host plant quality is known to influence reproductive strategies in insects (Wheeler, 1996). The eggs in this experiment hatched earlier in warmer conditions (Learmonth et al., 2026a) and the resulting larvae were therefore fed on cherry leaves since these were the only local trees in leaf at the time of hatching. Since mothers were originally collected from oak trees, all larvae were switched to oak leaves once they became available. Later-emerging larvae were also fed older leaves which are an inferior food source due to their greater concentration of tannins (Feeny, 1970). Finally, up to 15 larvae were housed together, where competition and occasional cannibalism between larvae was observed. Hence, there was large variation in resource acquisition because larvae were fed leaves of differing species and quality, and experienced different intensity of competition for resources. Similarly, resource acquisition could vary substantially in wild moths depending on host tree species and timing of hatching. On the other hand, it is possible that a trade-off between egg size and number does not occur in winter moths. Demonstrated examples of the number-quality trade-off in insects are scarce (García-Barros, 2000), and studies on other lepidoptera have often failed to demonstrate the trade-off, instead finding that females increase reproductive investment by laying more eggs of the same size (Green et al., 2021), or more eggs of larger size (Cauterruccio, 2012).

Egg size is widely accepted as a measure of offspring quality (Boivin and Gauvin, 2009; Clifford and Anderson, 2001; Fischer and Fiedler, 2001; Mäenpää and Smiseth, 2017; Smith and Fretwell, 1974; Torres-Vila and Rodríguez-Molina, 2002); however, there is no standardized method of measuring insect eggs. Measures such as area (Torres-Vila and Rodríguez-Molina, 2002), volume (Boivin and Gauvin, 2009) and mass (Fischer and Fiedler, 2001) have been reported. Here, we measured egg size as the cross-sectional area of the egg because single eggs weighed less than the repeatability of the available balance (0.01mg). Therefore we could not confirm the assumption that larger eggs weighed more and therefore would be assumed to contain more resources. It is possible that other measures of egg ‘size’ would reveal a number-quality trade-off. We measured the fitness effects of egg size under hot conditions; however larger eggs could have a fitness advantage in a different environment. Finally, we only measured two aspects of larval fitness – hatching success and growth rate. It is possible that other measures of fitness such as resistance to starvation or dispersal ability, would reveal a fitness benefit of egg size. Additionally, larvae were too small to be weighed before 18 days post hatching, but it is possible that differences in larval size at hatching could be equalized after 18 days of growth, or expressed in differential early survival.

## 5. Conclusion

In this study, we found that temperature had no direct effects on clutch size, egg size or their interaction. However, we found that increased temperature during resource acquisition (i.e. larval stage) indirectly led to larger clutch sizes, via effects on maternal size, suggesting that warmer spring temperatures could lead to larger adult populations in the following year. This might have implications for the rate of herbivory on host trees, and for those species that rely on winter moths as prey. We found no evidence for an offspring number-quality trade-off under any environmental conditions, possibly due to variation in resource acquisition. Combined with our finding that larger eggs did not have increased hatching success or growth rate under hot rearing conditions, this suggests that egg size may not be a measure of offspring quality in the winter moth, and therefore may be selectively neutral. Demonstrating life-history trade-offs remains a challenge in evolutionary biology, and our results suggest that we may need a more nuanced approach that considers multiple competing traits linked through complex direct and indirect causal pathways. Our findings emphasise the importance of considering stage-specific effects of temperature when predicting insects’ reproductive output under climate change.

## Acknowledgements

We thank Sam Crofts for his guidance on setting winter moth traps, and Laura Flenley for her guidance on measuring moth eggs. We thank Célestine Adelmant for the adult winter moth illustration used in figure 4

## Author contributions

Conceptualisation: HRG, BCS, RL; Data collection: HRG, RL; Methodology: HRG, BCS, RL; Formal Analysis: HRG; Visualization: HRG; Interpretation of results: HRG, BCS, RL; Writing - Original Draft: HRG; Writing - Review & Editing: HRG, BCS, RL. BCS and RL were funded by UKRI Frontiers award EP/X024520/1

## Data accessibility statement

All code for generating figures and analyses can be found at: *https://github.com/hannahglendell/WinterMothsTradeOffs*

## Competing interests statement

The authors declare no conflict of interest.

## Appendices

### Appendix 1 – Egg measuring protocol

Photographs measured using ImageJ(Schneider et al., 2012)

1. Use the line tool to draw a line of length 1mm on the scale bar.
2. Analyse -> set scale, enter 1.0 as the ‘known distance’ and make sure the pixel aspect ratio is equal to 1.0.
3. Image -> color -> split channels. Select only the ‘red’ channel to work with because this shows the greatest contrast between the eggs and the black background.
4. Image -> adjust -> threshold. Adjust the threshold if necessary to remove any highlighted background, but not too much so as to lose bits of egg. Click ‘apply’.
5. Use the brush tool in black to erase the scale bar and remove any hairs sticking out of the eggs.
6. Analyse -> analyse particles. Set the ‘size’ to ‘0.02 – Infinity’ and the circularity to 0.5 – 1.0. click ‘ok’.
7. Copy and paste the results into a spreadsheet.

**Figure A1.**
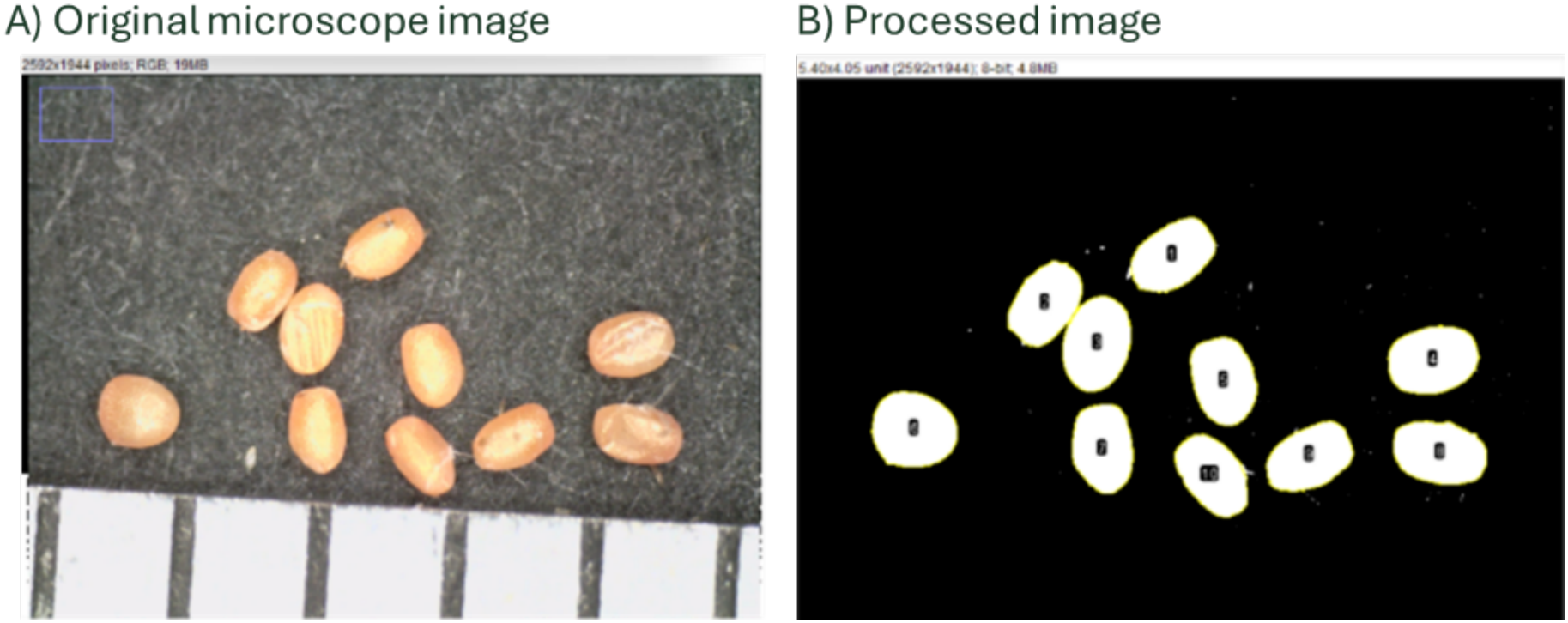
Egg measuring protocol. A) Example of an image taken with a DinoLite microscope. B) Example of a processed image.

### Appendix 2 – Female emergence across treatment combinations

Larval survival to pupation differed by temperature treatment, which subsequently resulted in different numbers of pupae from each acquisition treatment going into each allocation treatment. This resulted in different numbers of females emerged from each acquisition treatment (*Table A1*). Therefore, sample size was very small in cool and mean acquisition treatments, which meant that we had to exclude them from the analysis.

**Table A1.** Number of females emerged and mated in each treatment combination, and the total number emerged in each acquisition temperature.

|  | Resource acquisition treatment |  |  |  |  |  |
| Resource allo-cation treat-ment |  | ambient | cool | mean | warm | hot |
|---|---|---|---|---|---|---|
|  | ambient | 13 | 1 | 5 | 20 | 17 |
|  | cool | 21 | 1 | 2 | 25 | 26 |
|  | mean | 22 | 3 | 7 | 18 | 27 |
|  | warm | 20 | 1 | 4 | 26 | 25 |
|  | hot | 21 | 3 | 6 | 16 | 19 |
| Total number emerged |  | 97 | 9 | 24 | 105 | 114 |

### Appendix 3 – Distributions of clutch size and egg size

Egg size was approximately normally distributed. Clutch size (count data) was right-skewed and over-dispersed (*Figure A2*), which meant that we had to model it using a negative binomial distribution.

**Figure A2.**
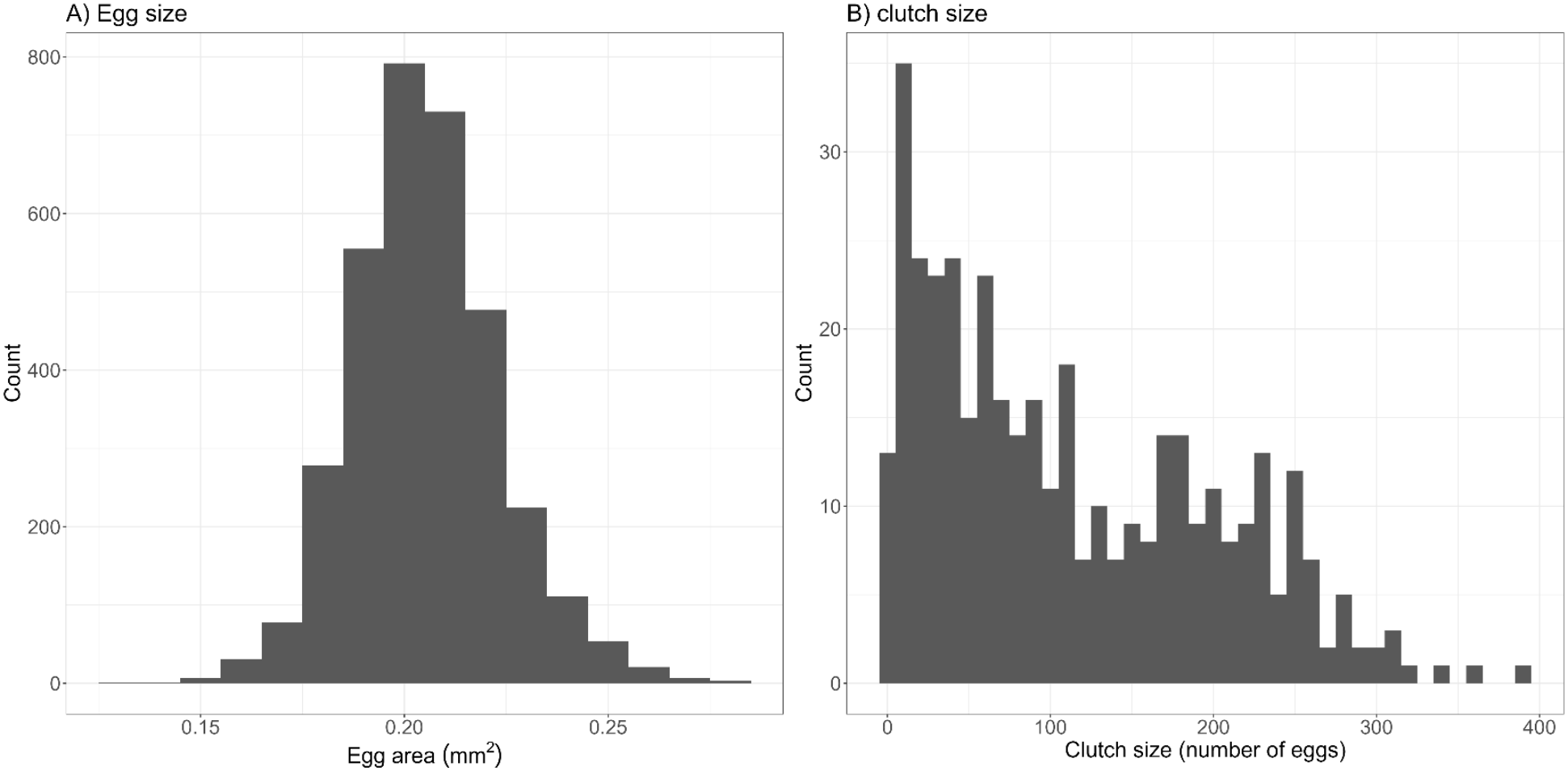
Histogram of distribution of A) clutch size of 3,381 individual egg measurements, B) clutch size for 349 clutches.

### Appendix 4 – Temperature during the periods of resource acquisition and allocation

We needed to define the periods of resource acquisition and allocation for two reasons: 1) so that we could compare the temperature in the ambient control group to the incubator treatments, and 2) so that we could convert the categorical temperature treatments into a continuous variable for use in SEM. To define the acquisition and allocation periods, we used key life cycle dates of winter moths in Wytham Woods in 2025. We defined ‘resource acquisition’ as the time between hatch date and pupation date, and ‘resource allocation’ as the time between pupation date and one month after emergence date. Hatch date and pupation date were obtained from Morley et al., 2025, who fitted sigmoidal curves to estimate tree budburst and winter moth larval half-fall of individual trees in Wytham Woods. We estimated emergence date using the median capture date of all winter moths caught in Wytham Woods in 2025 – those we caught for this study, and some caught using the same protocol for use in another experiment. The dates were as follows:

- **Hatch date:** 9^th^ April 2025; using median tree budburst date was as a proxy, since winter moths synchronise their spring hatching to coincide with host tree budburst (Buse and Good, 1996).
- **Pupation date:** 10^th^ May 2025; using median half-fall date of final-instar larvae as a proxy. Half-fall date is when 50% of total larvae descended from the tree to pupate in the ground.
- **Emergence date:** 28^th^ November 2025; using median capture date of 136 moths caught in Wytham Woods – those we caught for this study, and some caught using the same protocol for use in another experiment.

Therefore resource acquisition occurred between 9^th^ April – 10^th^ May, and resource allocation occurred between 10^th^ May – 28^th^ December.

For use in the path analysis, we calculated the mean temperature in each treatment in each period (*Table A2*). To compare temperature variability in the ambient control group to the incubator treatments, we also calculated the mean change in daily mean temperature (*mean* Δ*T*) and the standard deviation of change in daily mean temperature (*SD* Δ*T*) (*Table A2*).

**Table A2.** Mean temperature, mean change in daily mean temperature, and standard deviation of change in daily mean temperature, for all treatments during A) the period of resource acquisition, and B) the period of resource allocation.

| **A) Resource acquisition** |  |  |  |
| **Treatment** | **Mean (<sup>o</sup>C)** | **Mean *Δ*T (<sup>o</sup>C)**<br>(mean change in daily mean temperature) | **SD *Δ*T (<sup>o</sup>C)**<br>(standard deviation of change in daily mean temperature) |
|---|---|---|---|
| Ambient | 11.67 | 0.17 | 1.42 |
| Cool | 7.84 | 0.15 | 0.31 |
| Mean | 9.60 | 0.14 | 0.29 |
| Warm | 11.36 | 0.14 | 0.28 |
| Hot | 12.52 | 0.14 | 0.27 |
| **B) Resource allocation** |  |  |  |
| **Treatment** | **Mean (<sup>o</sup>C)** | **Mean *Δ*T (<sup>o</sup>C)**<br>(mean change in daily mean temperature) | **SD *Δ*T (<sup>o</sup>C)**<br>(standard deviation of change in daily mean temperature) |
| Ambient | 14.35 | -0.027 | 1.73 |
| Cool | 10.27 | -0.041 | 0.26 |
| Mean | 12.24 | -0.036 | 0.26 |
| Warm | 14.21 | -0.032 | 0.26 |
| Hot | 15.52 | -0.029 | 0.27 |

### Appendix 5 – Model outputs

#### 5.1 Clutch size models

##### Ambient, warm and hot larval treatments

*Family: nbinom2 (log)* | *Formula: clutch_size ~ larval_treatment * pupal_treatment + weight_mg_centered + (1* | *grandmotherID)+ weight_mg_centered*

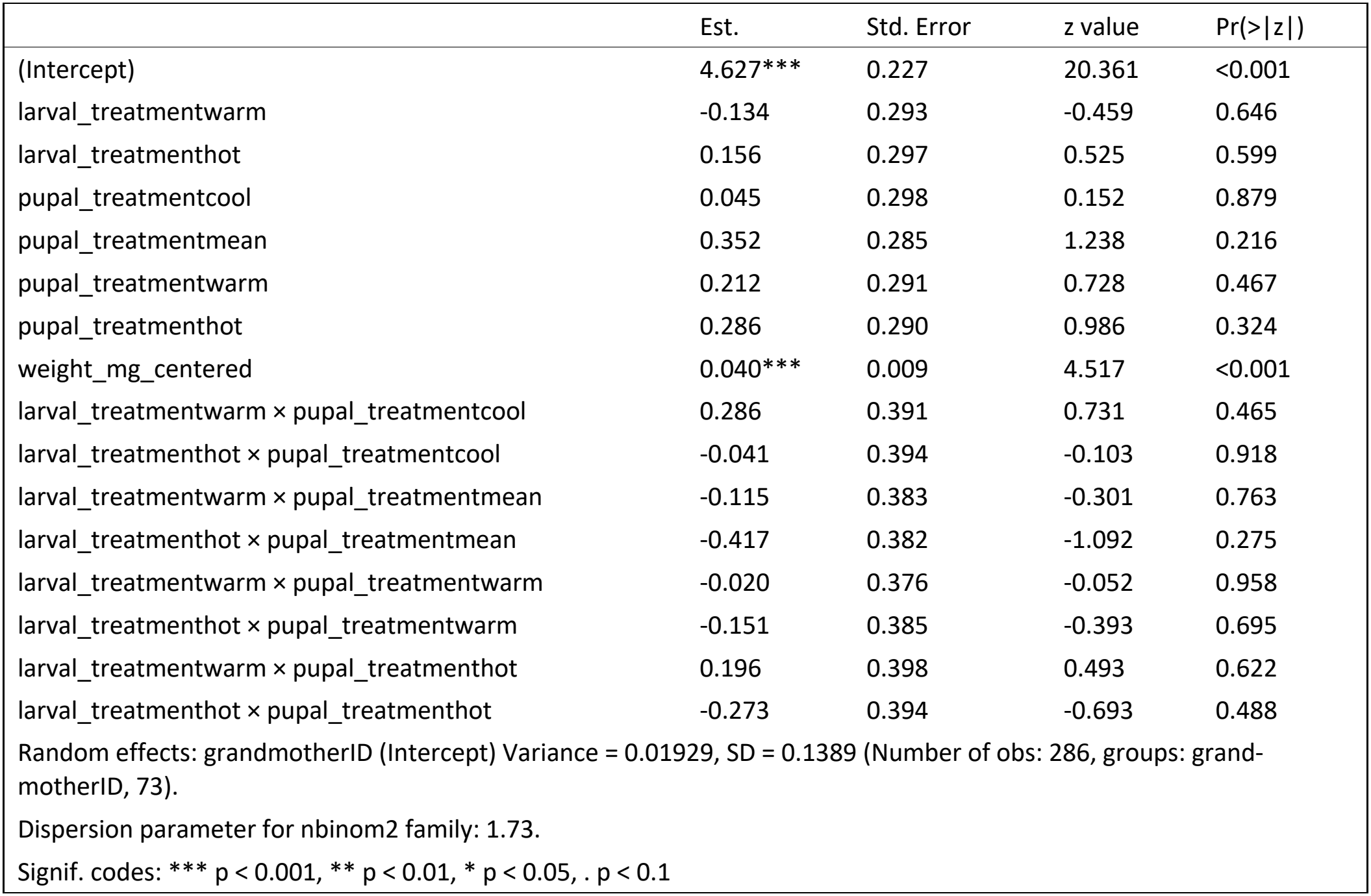

##### Comparing wild and ambient controls

*Family: nbinom2 (log)* | *Formula: clutch_size ~ larval_treatment*

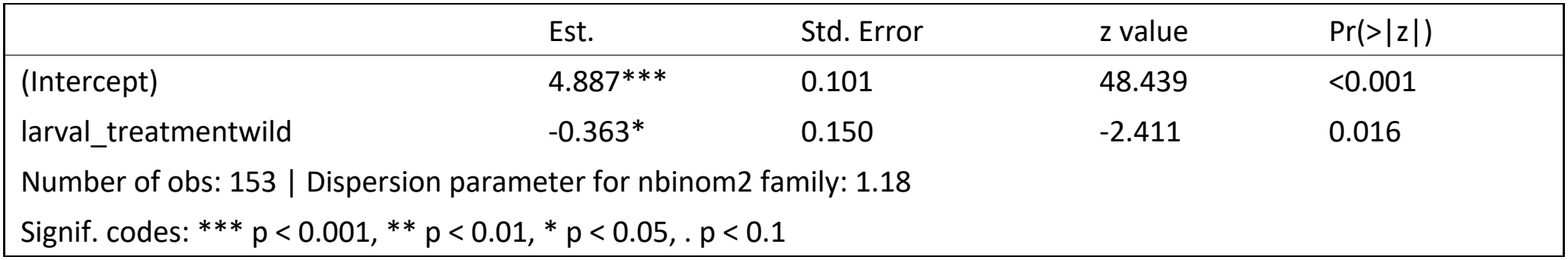

|  | Est. | Std. Error | z value | Pr(>\|z\|) |
|---|---|---|---|---|
| (Intercept) | 4.887*** | 0.101 | 48.439 | <0.001 |
| larval_treatmentwild | -0.363* | 0.150 | -2.411 | 0.016 |

Number of obs: 153 | Dispersion parameter for nbinom2 family: 1.18
Signif. codes: \*\*\* p < 0.001, \*\* p < 0.01, \* p < 0.05, . p < 0.1

#### 5.2 Egg size models

##### Ambient, warm and hot larval treatments

*Linear mixed model (REML)* | *Formula: area ~ larval_treatment * pupal_treatment + (1* | *grandmotherID/motherID) + weight_mg_centered*

|  | Est. | Std. Error | t value | Pr(>\|t\|) |
|---|---|---|---|---|
| (Intercept) | 0.214*** | 0.003 | 63.984 | <0.001 |
| larval_treatmentwarm | 0.001 | 0.004 | 0.274 | 0.784 |
| larval_treatmenthot | -0.007 | 0.005 | -1.637 | 0.102 |
| pupal_treatmentcool | -0.010* | 0.004 | -2.378 | 0.017 |
| pupal_treatmentmean | -0.015*** | 0.004 | -3.800 | <0.001 |
| pupal_treatmentwarm | -0.014** | 0.004 | -3.172 | 0.002 |
| pupal_treatmenthot | -0.018*** | 0.004 | -4.151 | <0.001 |
| weight_mg_centered | 0.000 | 0.000 | 0.038 | 0.970 |
| larval_treatmentwarm × pupal_treatmentcool | 0.004 | 0.006 | 0.743 | 0.458 |
| larval_treatmenthot × pupal_treatmentcool | 0.011+ | 0.006 | 1.843 | 0.065 |
| larval_treatmentwarm × pupal_treatmentmean | 0.007 | 0.006 | 1.252 | 0.211 |
| larval_treatmenthot × pupal_treatmentmean | 0.013* | 0.006 | 2.213 | 0.027 |
| larval_treatmentwarm × pupal_treatmentwarm | 0.004 | 0.006 | 0.722 | 0.471 |
| larval_treatmenthot × pupal_treatmentwarm | 0.015** | 0.006 | 2.586 | 0.010 |
| larval_treatmentwarm × pupal_treatmenthot | 0.004 | 0.006 | 0.630 | 0.529 |
| larval_treatmenthot × pupal_treatmenthot | 0.016* | 0.006 | 2.574 | 0.010 |

Random effects: motherID:grandmotherID Variance = 0.0001, SD = 0.0094 | grandmotherID Variance = 0.0000, SD = 0.0069 | Residual Variance = 0.0002, SD = 0.0139 (Number of obs: 2521, groups: motherID:grandmotherID = 256, grandmotherID = 72).
Signif. codes: \*\*\* p < 0.001, \*\* p < 0.01, \* p < 0.05, . p < 0.1

##### Comparing wild and ambient controls

*Linear model (lm)* | *Formula: area ~ larval_treatment*

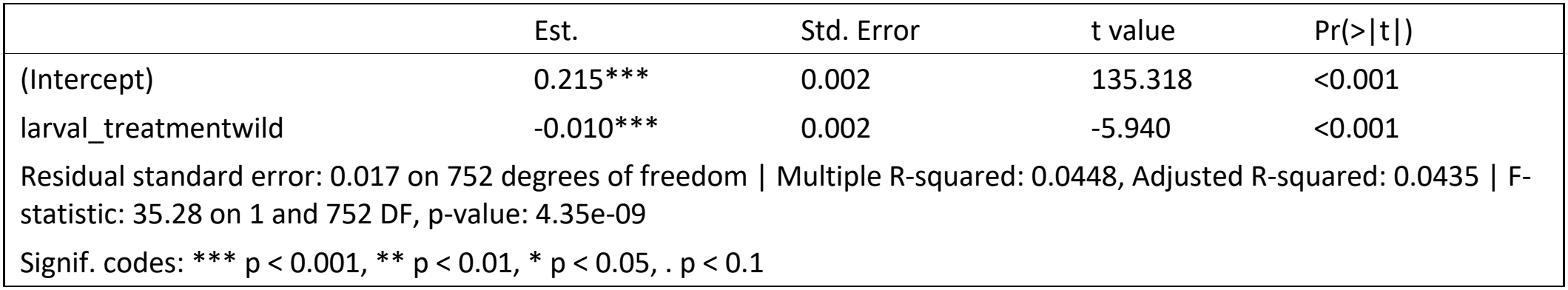

|  | Est. | Std. Error | t value | Pr(>\|t\|) |
|---|---|---|---|---|
| (Intercept) | 0.215*** | 0.002 | 135.318 | <0.001 |
| larval_treatmentwild | -0.010*** | 0.002 | -5.940 | <0.001 |

Residual standard error: 0.017 on 752 degrees of freedom | Multiple R-squared: 0.0448, Adjusted R-squared: 0.0435 | F-statistic: 35.28 on 1 and 752 DF, p-value: 4.35e-09
Signif. codes: \*\*\* p < 0.001, \*\* p < 0.01, \* p < 0.05, . p < 0.1

#### 5.3 Trade-off models

##### Laboratory-reared moths

*Linear mixed model (REML)* | *Formula: egg_mean_1A ~ clutch_size * larval_treatment + clutch_size * pupal_treatment + weight_mg + (1* | *grandmotherID)*

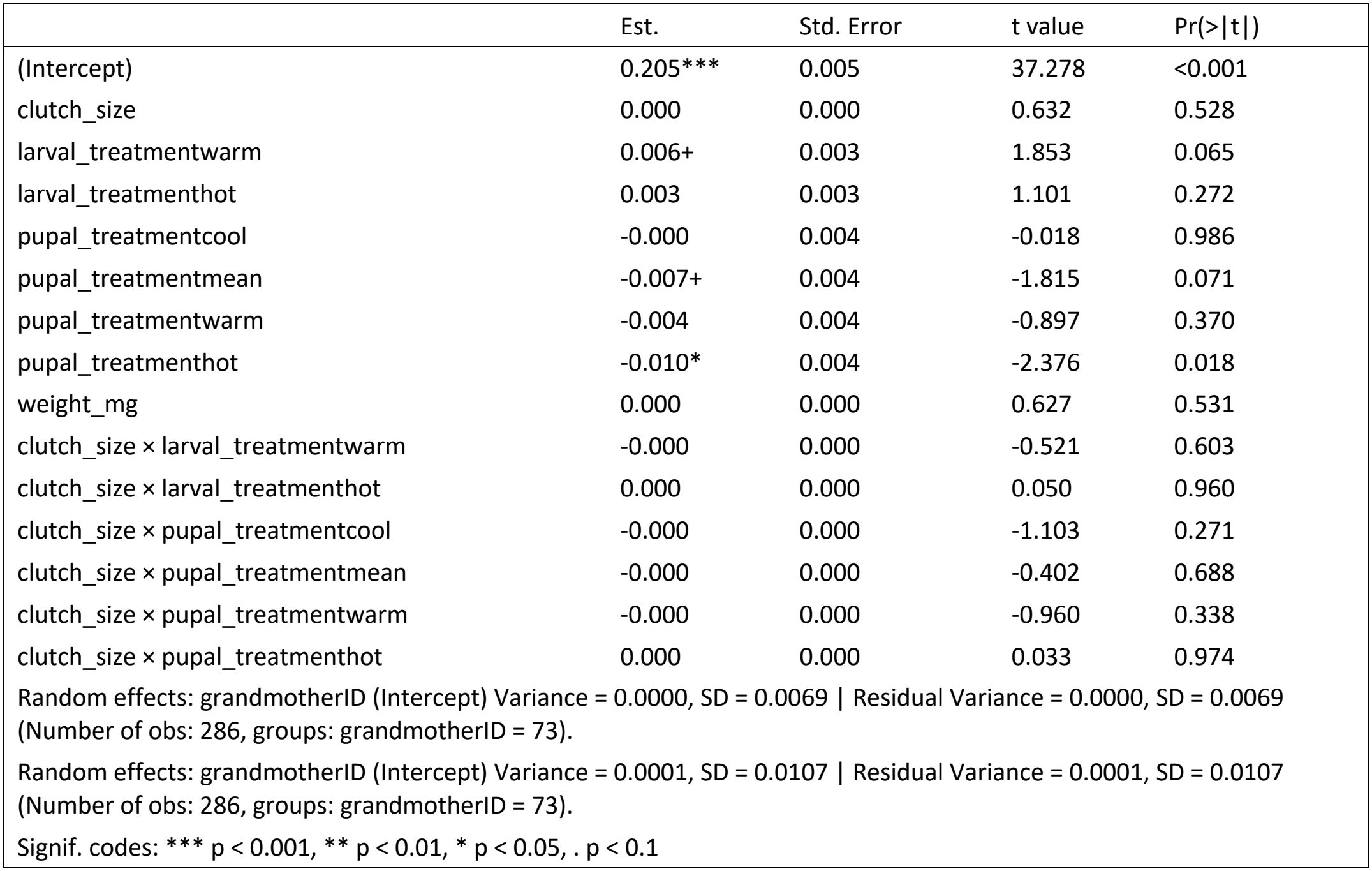

|  | Est. | Std. Error | t value | Pr(>\|t\|) |
|---|---|---|---|---|
| (Intercept) | 0.205*** | 0.005 | 37.278 | <0.001 |
| clutch_size | 0.000 | 0.000 | 0.632 | 0.528 |
| larval_treatmentwarm | 0.006+ | 0.003 | 1.853 | 0.065 |
| larval_treatmenthot | 0.003 | 0.003 | 1.101 | 0.272 |
| pupal_treatmentcool | -0.000 | 0.004 | -0.018 | 0.986 |
| pupal_treatmentmean | -0.007+ | 0.004 | -1.815 | 0.071 |
| pupal_treatmentwarm | -0.004 | 0.004 | -0.897 | 0.370 |
| pupal_treatmenthot | -0.010* | 0.004 | -2.376 | 0.018 |
| weight_mg | 0.000 | 0.000 | 0.627 | 0.531 |
| clutch_size × larval_treatmentwarm | -0.000 | 0.000 | -0.521 | 0.603 |
| clutch_size × larval_treatmenthot | 0.000 | 0.000 | 0.050 | 0.960 |
| clutch_size × pupal_treatmentcool | -0.000 | 0.000 | -1.103 | 0.271 |
| clutch_size × pupal_treatmentmean | -0.000 | 0.000 | -0.402 | 0.688 |
| clutch_size × pupal_treatmentwarm | -0.000 | 0.000 | -0.960 | 0.338 |
| clutch_size × pupal_treatmenthot | 0.000 | 0.000 | 0.033 | 0.974 |

Random effects: grandmotherID (Intercept) Variance = 0.0000, SD = 0.0069 | Residual Variance = 0.0000, SD = 0.0069 (Number of obs: 286, groups: grandmotherID = 73).
Random effects: grandmotherID (Intercept) Variance = 0.0001, SD = 0.0107 | Residual Variance = 0.0001, SD = 0.0107 (Number of obs: 286, groups: grandmotherID = 73).
Signif. codes: \*\*\* p < 0.001, \*\* p < 0.01, \* p < 0.05, . p < 0.1

##### Wild moths

*Linear model (lm) | Formula: egg_mean_1A ~ clutch_size*

|  | Est. | Std. Error | t value | Pr(>\|t\|) |
|---|---|---|---|---|
| (Intercept) | 0.204*** | 0.002 | 97.459 | <0.001 |
| clutch_size | -0.000 | 0.000 | -0.096 | 0.924 |

Residual standard error: 0.012 on 67 degrees of freedom \| Multiple R-squared: 0.0001, Adjusted R-squared: -0.0148 \| F-statistic: 0.01 on 1 and 67 DF, p-value: 0.924
Signif. codes: \*\*\* p < 0.001, \*\* p < 0.01, \* p < 0.05, . p < 0.1

#### 5.4 Hurdle models

Hurdle models fit a separate model for zero and non-zero values. The zero-inflated part models the probability that an individual lays at least one egg. The conditional part models the number of eggs laid, given that at least one egg is laid. The model was fitted using the *glmmTMB* package and a zero-truncated negative binomial model. The model found that no fixed effect explained why some females laid no eggs, and therefore justified removing zero values from the PSEM model, which cannot fit hurdle models.

*Family: truncated_nbinom2 (log)* | *Formula: clutch_size ~ larval_treatment + pupal_treatment + weight_mg_centered + (1* | *grandmotherID)* | *ZI: ~ larval_treatment + pupal_treatment + weight_mg_centered*

| component |  | Est. | Std. Error | z value | Pr(>\|z\|) |
|---|---|---|---|---|---|
| conditional | (Intercept) | 4.636*** | 0.144 | 32.200 | <0.001 |
|  | larval_treatmentwarm | -0.036 | 0.124 | -0.291 | 0.771 |
|  | larval_treatmenthot | -0.008 | 0.117 | -0.072 | 0.942 |
|  | pupal_treatmentcool | 0.135 | 0.155 | 0.872 | 0.383 |
|  | pupal_treatmentmean | 0.150 | 0.153 | 0.980 | 0.327 |
|  | pupal_treatmentwarm | 0.150 | 0.153 | 0.981 | 0.327 |
|  | pupal_treatmenthot | 0.256 | 0.161 | 1.593 | 0.111 |
|  | weight_mg_centered | 0.041*** | 0.009 | 4.572 | <0.001 |
| zero_inflated | (Intercept) | -2.587*** | 0.695 | -3.720 | <0.001 |
|  | larval_treatmentwarm | -0.215 | 0.584 | -0.368 | 0.713 |
|  | larval_treatmenthot | -0.228 | 0.592 | -0.384 | 0.701 |
|  | pupal_treatmentcool | 0.507 | 0.718 | 0.705 | 0.481 |
|  | pupal_treatmentmean | -0.355 | 0.844 | -0.421 | 0.674 |
|  | pupal_treatmentwarm | -0.416 | 0.842 | -0.494 | 0.621 |
|  | pupal_treatmenthot | 0.121 | 0.798 | 0.152 | 0.879 |
|  | weight_mg_centered | -0.035 | 0.042 | -0.814 | 0.415 |
| dispersion | (Intercept) | 1.678 |  |  |  |

Random effects (Conditional): grandmotherID (Intercept) Variance = 0.03317, SD = 0.1821 (Number of obs: 316, groups: grandmotherID, 73).
Dispersion parameter for truncated\_nbinom2 family: 1.68.
Signif. codes: \*\*\* p < 0.001, \*\* p < 0.01, \* p < 0.05, . p < 0.1

#### A5.5 Piecewise SEM model

Only warm and hot acquisition treatments were included in the path analysis, because sample size was too small in the cool and mean acquisition treatments (*Appendix 3*).

##### Standardised path coefficients - direct, summed indirect, total, and mediator effects

| **Effect_Type** | **Effect_Name** | **Standardised Effect** | **Bias** | **Std. Err.** | **Lower CI** | **Upper CI** |
|---|---|---|---|---|---|---|
| DIRECT: | numerical.lar-val.treatment | 0.536* | -0.002 | 0.056 | 0.411 | 0.634 |
|  | numerical.pu-pal.treatment | 0.027 | 0.000 | 0.060 | -0.093 | 0.144 |
| INDIRECT: | - | - | - | - | - | - |
| TOTAL: | numerical.lar-val.treatment | 0.536* | -0.002 | 0.056 | 0.411 | 0.634 |
|  | numerical.pu-pal.treatment | 0.027 | 0.000 | 0.060 | -0.093 | 0.144 |
| MEDIATORS: | - | - | - | - | - | - |

| **Effect_Type** | **Effect_Name** | **Standardised Effect** | **Bias** | **Std. Err.** | **Lower CI** | **Upper CI** |
|---|---|---|---|---|---|---|
| DIRECT: | numerical.lar-val.treatment | -0.003 | -0.007 | 0.058 | -0.117 | 0.109 |
|  | numerical.pu-pal.treatment | 0.030 | -0.004 | 0.046 | -0.056 | 0.125 |
|  | weight.mg | 0.225* | 0.006 | 0.066 | 0.085 | 0.344 |
| INDIRECT: | numerical.lar-val.treatment | 0.121* | 0.004 | 0.042 | 0.040 | 0.198 |
|  | numerical.pu-pal.treatment | 0.006 | 0.001 | 0.014 | -0.020 | 0.038 |
| TOTAL: | numerical.lar-val.treatment | 0.117* | -0.003 | 0.045 | 0.025 | 0.202 |
|  | numerical.pu-pal.treatment | 0.036 | -0.004 | 0.049 | -0.056 | 0.138 |
|  | weight.mg | 0.225* | 0.006 | 0.066 | 0.085 | 0.344 |
| MEDIATORS: | weight.mg | 0.127* | 0.005 | 0.047 | 0.041 | 0.217 |

| **Effect_Type** | **Effect_Name** | **Standardised Effect** | **Bias** | **Std. Err.** | **Lower CI** | **Upper CI** |
|---|---|---|---|---|---|---|
| DIRECT: | numerical.lar-val.treatment | 0.013 | -0.012 | 0.063 | -0.107 | 0.135 |
|  | numerical.pu-pal.treatment | -0.101 | 0.002 | 0.057 | -0.211 | 0.014 |
|  | weight.mg | 0.026 | 0.015 | 0.094 | -0.154 | 0.212 |
| INDIRECT: | numerical.lar-val.treatment | 0.014 | 0.010 | 0.051 | -0.076 | 0.123 |
|  | numerical.pu-pal.treatment | 0.001 | 0.000 | 0.007 | -0.008 | 0.022 |
| TOTAL: | numerical.lar-val.treatment | 0.027 | -0.002 | 0.061 | -0.104 | 0.139 |
|  | numerical.pu-pal.treatment | -0.101 | 0.002 | 0.057 | -0.211 | 0.015 |
|  | weight.mg | 0.026 | 0.015 | 0.094 | -0.154 | 0.212 |
| MEDIATORS: | weight.mg | 0.014 | 0.010 | 0.054 | -0.082 | 0.127 |

Notes: Standardised effects are reported alongside bootstrapped bias, standard errors, and 95% BCa confidence intervals. Bootstrap replicates: R = 1000, grouped by grandmotherID.
Significance code: \* 95% confidence interval does not contain zero.

### Appendix 6– Model checks

An example of the sort of model checks done on all models in this analysis. Shown here for the model of larval growth rate.

**Figure A5.**
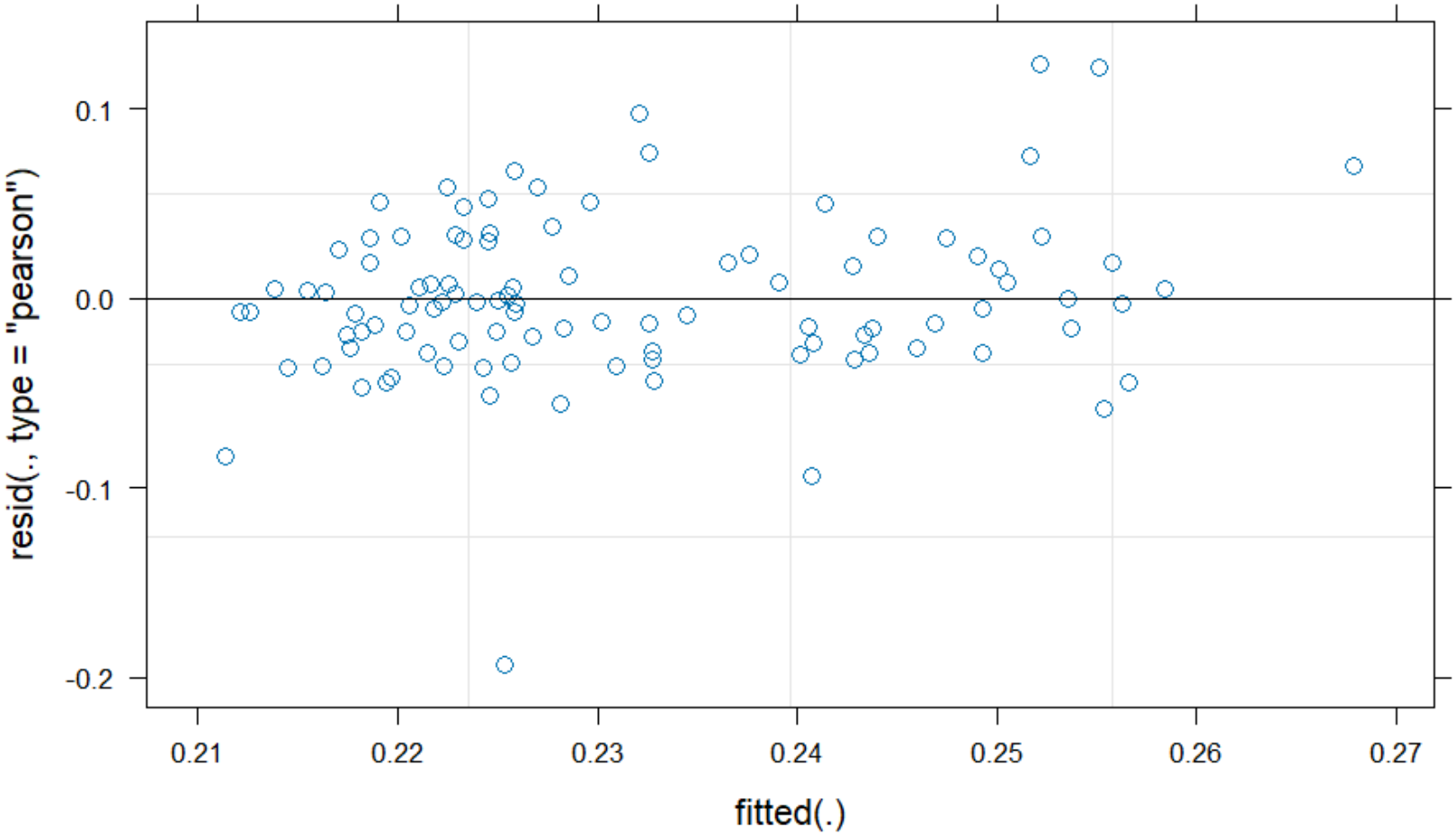
Residuals vs fitted values, to check for equal variance.

**Figure A6.**
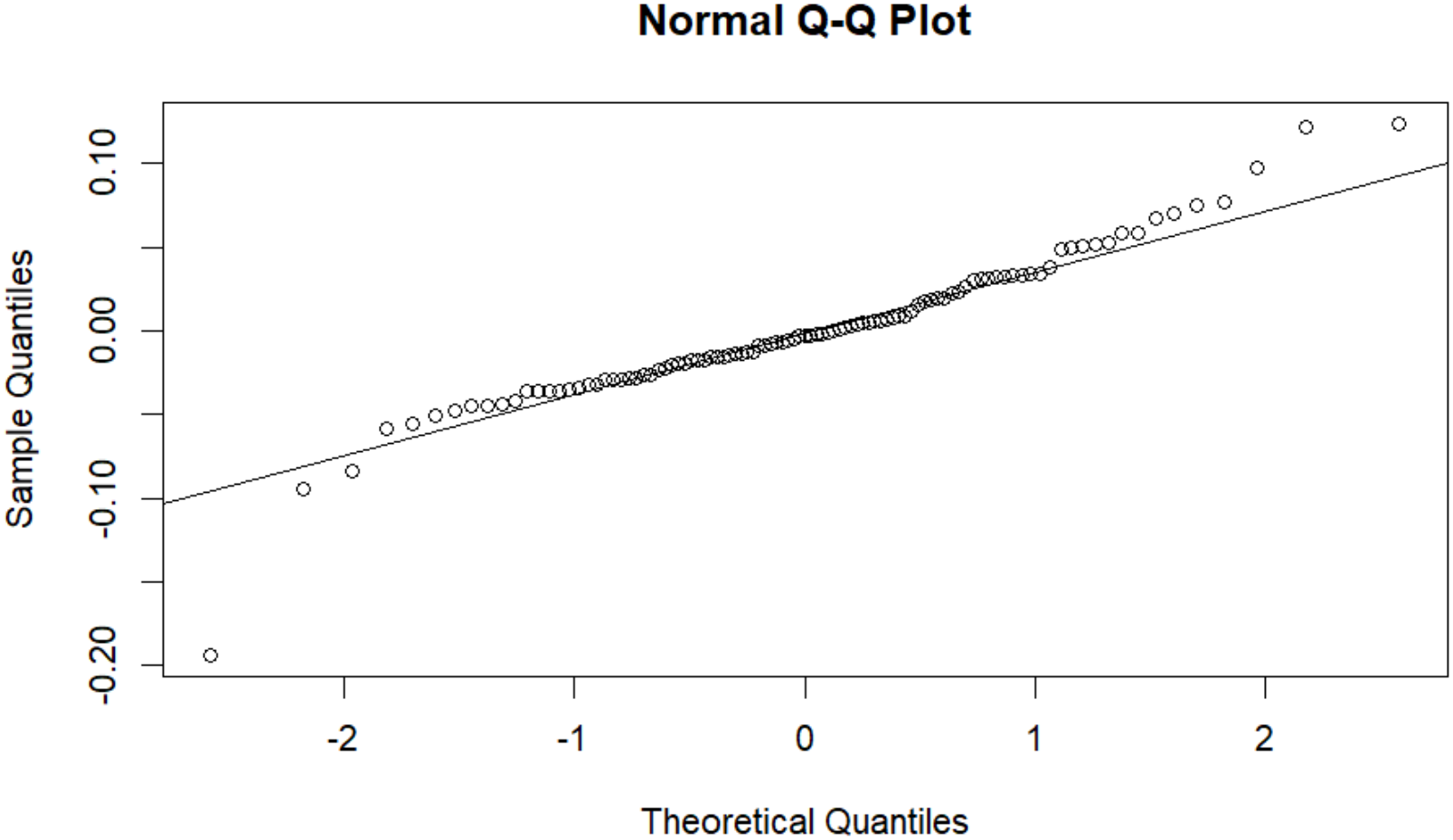
Q-Q plot to check residuals are normally distributed.

## Notes

### Competing Interest Statement

The authors have declared no competing interest.

